# Reconsidering Unit Resolution: High-Performance DIA on an Ion Trap MS

**DOI:** 10.64898/2026.12.26.776899

**Authors:** Lauren Fields, Bo Wen, Chris Hsu, Vagisha Sharma, Deanna L. Plubell, Philip M. Remes, Lilian R. Heil, Michael J. MacCoss

## Abstract

Data-independent acquisition (DIA) was first implemented on a linear ion trap (LIT), yet the field has since moved almost entirely to high-resolution accurate mass (HRAM) instruments, and current DIA software relies on a fragment mass accuracy that a unit-resolution LIT cannot provide. Herein, we present a coupled optimization of the analysis and acquisition of DIA data on the Thermo Stellar MS, a LIT that acquires MS2 spectra at up to 200 kDa/s, equivalent to a 200 Hz mass scan-out frequency across a 200-1200 *m/z* MS2 range. Using gas-phase fractionation, four software changes increased precursor identifications 3.2-fold: disabling MS1 scoring, constraining the search space with a matched Orbitrap Astral measurement, recalibrating fragment *m/z* with MARS (Mass Accuracy Recalibration System), a new tool introduced here that conditions on the local ion environment of each peak, and refining the spectral library with Carafe. A nine-factor design of experiments then identified MS1 exclusion and a 700 ppm MS2 mass accuracy recalibration threshold as the dominant DIA-NN parameters. Optimizing injection time, scan rate, MS2 scan range, automatic gain control target, and collision energy showed that the fastest scan rate paired with 2-Th isolation windows identified 70% more precursors than the slowest. The final method identified 48,232 precursors from a single 24-min injection with 2-Th isolation windows, a 2.8-fold increase over the baseline method. In a three-proteome mixture, median log2 ratios fell within 0.22 of their expected values across 1.5- to 9-fold changes, demonstrating that a unit-resolution LIT can support deep, quantitative DIA proteomics when acquisition and analysis are optimized together.

## Introduction

While data-independent acquisition (DIA) is currently dominated by high-resolution accurate mass (HRAM) platforms, the methodology was originally conceived and executed on low-resolution linear ion traps (LIT) approximately twenty years ago.^1, 2^ As proteomics gained traction in analysis of highly complex proteomes, DIA largely migrated to HRAM platforms, using Orbitrap and time-of-flight (TOF) mass analyzers to resolve overlapping isotopic envelopes and chimeric spectra that are inherent to wide-window DIA acquisition.^3, 4^ Still, ion-trap mass analyzers have considerable advantages, including near-single-ion sensitivity, fast scan speeds, robustness, and lower relative cost but are still underutilized in the current landscape of DIA proteomics.^5^ Recent advances in low-input proteomics have demonstrated this utility, showing that LIT-DIA begins to outperform Orbitrap-based DIA at loads below 10 ng.^6, 7^ Despite this renewed interest, the lack of high mass accuracy remains a primary computational bottleneck, as conventional search engines are designed to use mass accuracy to filter false discoveries.^8^

The Thermo Scientific Stellar mass spectrometer (MS) is a modern, high-speed instrument specifically optimized to leverage the hallmark advantages of the LIT.^9^ While modern LITs have the potential to bridge the gap between discovery-scale depth and highly-multiplexed clinical quantification,^10^ the primary hurdle for mainstream adoption of LIT-DIA is that current software ecosystems are designed under HRAM assumptions, relying on ppm-scale fragment matching and highly calibrated precursor masses.^11, 12^ Thus, extensive reevaluation of both analysis and acquisition parameters is required to adapt these tools for compatibility with unit-resolution datasets.

Our hypothesis was that identification confidence can be effectively redistributed from fragment mass accuracy onto orthogonal evidence dimensions, including retention time (RT), fragment-pattern matching against a constrained library, and instrument-specific spectral modeling. The resulting strategy leverages a peptide-centric search framework, restricting our hypothesis space to a defined list of peptides, thereby sharply reducing the multiple-hypothesis cost inherent in searching large sequence databases. In this way, the focus shifts to finding direct evidence for specific analytes rather than interpreting every individual spectrum in isolation.^13, 14^ We contend that modern RT prediction models (e.g., Prosit,^15^ AlphaPeptDeep,^16^ Carafe^17, 18^) have become accurate enough that narrow RT windows can now carry the discriminatory weight that fragmentation mass accuracy would otherwise provide.^15–17, 19^

Optimization of current DIA analysis methods, such as DIA-NN, is non-trivial in a multi-factor search space, where multiple parameters can jointly determine the optimal output. Definitive Screening Designs (DSDs), introduced by Jones and Nachtsheim, offer a highly-efficient solution, estimating all main effects free of aliasing with two-factor interactions, and detecting curvature, in just 2*n*+1 runs, where *n* is the number of parameters optimized.^20^ This is orders of magnitude more efficient than the 3*^n^* runs required for a traditional full factorial design, allowing 10 or more parameters to be optimized on a practical timescale. While design of experiments has been widely adopted in engineering, it has been adopted more slowly in mass spectrometry, where it has been used to optimize parameters for both data acquisition and data analysis.^21–23^ In this work, we employed a design of experiments approach, reminiscent of a DSD, to optimize DIA-NN parameters for unit-resolution DIA data.

Herein, we developed a systematic framework for discovery DIA proteomics on a unit-resolution linear ion trap. Building on data acquired by gas-phase fractionation (GPF), in which each injection sampled a 100-*m/z* precursor range with 1-Th isolation windows, before extending to single-injection acquisition across *m/z* 400–900, we established a rational analysis baseline through four measured software increments, disabling the MS1 search, constraining the search space using a matched Orbitrap Astral run as a sensitivity prior, applying our new Mass Accuracy Recalibration System (MARS), and refining the spectral library with Carafe. Together these yielded a 3.2-fold gain in precursor identifications compared to baseline. To our knowledge, MARS is the first fragment-level mass recalibration for an ion trap that adjusts for other local ions of each measured *m/z*. We then optimized the DIA-NN search parameters with a custom design of experiments and tuned the acquisition parameters through systematic optimization. Finally, we demonstrated that these optimized parameters can be applied to new sample matrices by evaluating the depth and quantitative response of the optimized method using a three-proteome mix.

## Experimental

### Sample preparation

HeLa were prepared as previously described.^24^ In brief, HeLa S3 cells were maintained in standard DMEM containing 10% fetal bovine serum (FBS), and grown to roughly 70% confluency. Harvested cells were rinsed in 1x DPBS, recovered by centrifugation, and resulting pellets were stored at −80 °C until lysis. Pellets were lysed in a 2% SDS buffer with sonication, and total protein was quantified by bicinchoninic acid (BCA) assay (Pierce, Thermo Fisher Scientific). Lysates were normalized to 1 µg/µL in 1% SDS, then reduced in 20 mM dithiothreitol and alkylated in 40 mM iodoacetamide. Sample cleanup was carried out using the protein aggregation capture (PAC) approach.^25, 26^ For PAC, lysates were first combined with 80 µL of MagReSyn Hydroxyl beads (ReSyn Biosciences) and incubated for 5 minutes at room temperature. Protein aggregation onto the paramagnetic beads was then induced by adding acetonitrile (ACN) to a final concentration of 70%, followed by a 20-minute incubation at room temperature. Beads were subsequently washed three times in 95% ACN and twice in 70% ethanol (EtOH). Once residual solvent had been removed, on-bead digestion was performed with trypsin in 50 mM ammonium bicarbonate at an enzyme-to-protein ratio of 1:20, proceeding for 3 hours at 47 °C. Peptides were dried by SpeedVac and stored at −80 °C until analysis. Immediately before LC-MS, samples were resuspended in 0.1% formic acid (FA).

### Liquid Chromatography

Peptides were separated on a Thermo Scientific Vanquish Neo UHPLC System (Thermo Fisher Scientific) operated in trap-and-elute mode. Samples were loaded onto a 0.5 cm, 300 μm inner diameter trap column and a 15 cm, 150 µm inner diameter C18 PepSep separation column held at 40 °C. Mobile phase A was 0.1% formic acid in water and mobile phase B was 0.1% formic acid in 80% acetonitrile. The 24-minute gradient ramped from 3 to 38% B over 22 min at 1.0–1.3 µL/min, followed by a wash to 99% B and re-equilibration. The autosampler was held at 4 °C, and 1.0 µg of peptide was loaded per injection.

### MS acquisition

#### Stellar Acquisition

All Stellar data were acquired on a Thermo Scientific Stellar Mass Spectrometer (Thermo Fisher Scientific) in positive nanospray ionization mode at a spray voltage of 2,500 V, an ion transfer tube temperature of 300 °C, and a collision gas pressure of 8 mTorr, using the peptide application mode and a 12 s chromatographic peak width. Every method paired an ion-trap MS1 survey scan, acquired at 67 kDa/s, *m/z* 400–900, automatic gain control (AGC) target 52,500, maximum injection time (IT) 50 ms, with DIA MS2 scans fragmented by higher-energy collisional dissociation (HCD) at a normalized collision energy (CE). Data were acquired either by GPF, in which five injections each surveyed a 100-*m/z* precursor range spanning *m/z* 400–900, or by single-injection DIA spanning the full *m/z* 400–900 precursor range. Per-experiment parameters are given in **Table S1**. The baseline method acquired GPF DIA at 125 kDa/s with 1-Th isolation windows and a normalized CE of 30, prior to any optimization.

#### Automatic injection time validation

The automatic IT mode was validated using a timing-characterization approach adapted from Hsu, et al.^24^ The H-ESI spray voltage was set to 0 V so that, in the absence of ions, the ion trap never reached its AGC target and every scan filled for its full maximum IT, isolating the achieved acquisition rate as a function of the set IT and instrument overhead alone. DIA MS2 scans were acquired across the nine combinations of scan rate (67, 125, and 200 kDa/s) and MS2 scan range (500, 1,000, and 1,250 Da) at an AGC target of 100%, with the maximum IT set to 10, 20, 30, or 40 ms or to the automatic mode, each in triplicate (135 acquisitions). The achieved acquisition rate was measured against IT to locate the longest IT that did not reduce the rate, against which the automatic selection was compared.

#### Acquisition parameter optimization

Acquisition was optimized on single-injection data (*m/z* 400–900) altering a single-parameter at a time and assessing each in triplicate. Scan rate and MS2 scan range were co-optimized across nine combinations, pairing MS2 acquisition rates of 67, 125, and 200 kDa/s with isolation windows of 8, 4, and 2 Th, respectively, and MS2 scan ranges of 500, 1,000, and 1,250 Da, at an AGC target of 100%. From the optimum of these experiments, the AGC target was swept from 25 to 200%, and finally the normalized CE was swept from 17 to 35. Except where swept, the CE was held at 22 for the scan-rate and AGC experiments. The optimized method acquired single-injection DIA at 200 kDa/s with 2-Th isolation windows (250 windows spanning *m/z* 400–900), an MS2 scan range of *m/z* 200–1200, an AGC target of 50%, automatic IT, and a normalized CE of 20.

For optimized methods, the settings remained the same as before with a few exceptions. Given that one of the advantages of GPF acquisition is increased resources for discrete mass ranges, we did not alter AGC target nor scan rate. However, we adjusted the maximum injection time mode to “auto” (was 20 ms), and then the HCD collision energy to 20% (was 30%). For the single-injection acquisitions, baseline parameters were an MS2 HCD collision energy of 30%, scan rate of 125 kDa/s, RF lens of 30%, “standard” AGC target.

#### Astral Zoom Acquisition

Reference data for the same HeLa digest were acquired on an Thermo Scientific Orbitrap Astral Zoom MS (Thermo Fisher Scientific). GPF DIA used four 2-Th-windowed precursor ranges spanning *m/z* 400–900, with an Orbitrap MS1 survey at 240,000 resolution (*m/z* 375–985) and EASY-IC lock-mass correction, Astral MS2 detection over *m/z* 200–1960 at a normalized CE of 27, and an AGC target of 250%. A matched single-injection acquisition spanning *m/z* 400–900 was also collected.

#### Eclipse Acquisition

Reference data were acquired on an Thermo Scientific Orbitrap Eclipse Tribrid MS (Thermo Fisher Scientific) coupled to a Vanquish Neo operated in trap-and-elute mode with the same column and 24-min chromatographic gradient used for the Stellar acquisition. Data were acquired in positive nanospray ionization mode at a spray voltage of 2,500 V and an ion transfer tube temperature of 300 °C, using the peptide application mode, an RF lens of 40%, and a default charge state of 3. An Orbitrap MS1 survey at 30,000 resolution (*m/z* 400–900, normalized AGC target 100%) was paired with Orbitrap MS2 detection at 30,000 resolution over *m/z* 200–2,000 (normalized AGC target 800%), with HCD at a normalized CE of 27 and automatic IT (54 ms) for both scan types. To match the cycle time achieved under Stellar acquisition, 16 *m/z* isolation windows were used for DIA acquisition.

#### Three-proteome Mix

Commercial tryptic digests of HeLa cells (Pierce HeLa Protein Digest Standard, Thermo Fisher Scientific, San Jose, CA), *Saccharomyces cerevisiae* (MS Compatible Yeast Protein Extract Digest, Promega, Madison, WI), and *Escherichia coli* (MassPREP *E. coli* Digest Standard, Waters, Milford, MA) were reconstituted in 0.1% formic acid and brought to 0.40 µg/µL based on the vendor-stated amounts. Six mixtures were prepared following the design of Guzman et al.,^27^ holding human peptides at 50% of total mass while *E. coli* and yeast were varied reciprocally (*E. coli*/human/yeast: 5/50/45, 10/50/40, 20/50/30, 30/50/20, 40/50/10, and 45/50/5). The two extreme mixtures were prepared directly, and the four intermediate mixtures were blended from them by volume, so that every composition is a linear combination of the same two preparations. 1 µg of each mixture was injected in triplicate with the optimized single-injection method on the 24-min gradient, in three blocks that each contained every mixture once in randomized order, with a 10-min blank injection between samples.

Data were searched in DIA-NN 2.2.0 against a Carafe-refined spectral library with MS1 scoring disabled and match-between-runs, at 1% precursor FDR. The library and search used a FASTA of reviewed (Swiss-Prot) canonical sequences from the human (UP000005640), yeast (UP000002311), and E. coli K-12 (UP000000625) reference proteomes (accessed 2026-10-09) combined with a universal contaminant library,^28^ totaling 31,267 entries. Precursors and protein groups were assigned to a species from the UniProt name suffix of every protein they mapped to, and those mapping to more than one species were excluded. For ratio analysis, precursors were retained when quantified in at least two of three injections of both mixtures being compared, and the log2 ratio of the mean DIA-NN normalized precursor intensity between the two mixtures was plotted against the log2 mean intensity in the denominator mixture.

### Computational pipeline

#### General notes

Sample-specific spectral libraries were generated with Carafe 2.2.0;^17^ an initial DIA-NN search of the recalibrated data provided the training input, from which Carafe fine-tuned MS2-intensity and RT predictions into a refined in silico library, run in general mode with tryptic specificity (one missed cleavage), fixed carbamidomethylation, peptide lengths of 7–35 residues, precursor charges 2–4, a fragment *m/z* range of 200–1200, and a 1% training false-discovery rate (FDR). Library searching was performed with DIA-NN 2.2.0^11^ against the Carafe library using in silico tryptic digestion with up to one missed cleavage and N-terminal methionine excision, carbamidomethylation of cysteine as a fixed modification, peptide lengths of 7–35 residues, precursor charges 2–4, precursor *m/z* 300–1800, fragment *m/z* 200–1800, match-between-runs, and a 1% precursor FDR.

#### Modeling of interference-free transitions

The number of interference-free transitions for co-isolated peptides was computed from a Carafe-predicted human spectral library (1,568,075 precursors at charge 2–3; singly-charged b/y, no-loss fragment ions; top-6 most intense fragments per precursor). A transition is counted as interference-free when no fragment ion of any other precursor co-isolated in the same precursor-isolation window falls within the tolerated *m/z* window. Six mass-selectivity methods were evaluated at two precursor-isolation widths (2 and 4 *m/z*): the LIT at 0.7, 0.3, and 0.1 Th, with the tolerance set to a constant peak width (full-width at half-maximum, FWHM), and the Orbitrap at 15k, 60k, and 100k resolving power, with the tolerance set to the fragment *m/z* divided by the resolving power and floored at 10 ppm. The analysis was run both without a retention-time constraint and with a retention-time filter, in which an interfering precursor was additionally required to co-elute within 0.2 min of the target using Carafe-predicted retention times. For each method and isolation width, the number of peptides retaining at least *n* of six interference-free transitions was recorded for *n* from 1 to 6.

#### FASTA filtering

The DIA-NN search space was constrained using a matched Orbitrap Astral measurement of the same HeLa digest as a sensitivity prior. The human proteome FASTA was first reduced to proteins identified in the Astral DIA-NN report, retaining their full sequences. Precursors in the Astral report were then ranked by summed MS1 apex area (Ms1.Apex.Area), and the top N% by intensity were retained, with N evaluated as described below; the full sequence of every protein carrying at least one retained precursor was written to a filtered FASTA for in silico digestion by DIA-NN. Filtering thresholds from 10 to 100% were evaluated, and the top 50% was carried forward as the most aggressive filter that preserved proteome coverage.

#### Mass Accuracy Recalibration System (MARS)

MS2 spectra underwent post-acquisition recalibration with our Mass Accuracy Recalibration System (MARS; v. 0.1.4), a per-spectrum, peak-resolved *m/z* correction that learns spectrum-dependent fragment-mass bias from spectral-library matches using a gradient-boosted regression model. For recalibration, MARS was supplied with the mzML file, a spectral library providing the expected fragment *m/z* for peptides whose precursor mass falls within each DIA isolation window, and optional auxiliary metadata files supplying retention-time windows and instrument RF temperatures. Libraries were provided in parquet format following generation in DIA-NN, which was used to define per-peptide RT windows. By default, MARS applies a 5 s tolerance window for RT. For each MS2 spectrum, candidate library peptides were retrieved by indexing the library into 30-Th precursor bins and selecting entries whose precursor *m/z* fell within the DIA isolation window and whose RT window contained the spectrum RT. For each expected fragment of a matched peptide, the most intense observed peak within an *m/z* tolerance of the theoretical fragment *m/z* was selected (default tolerance ± 0.3 Th), subject to a minimum-intensity threshold of 500. For each matched pair, the calibration error was recorded along with the peak metadata.

A gradient-boosted regression model (XGBoost) was trained to predict Δ *m/z* from up to 16 features describing the observation. Features are outlined in **Table S2**. The model was trained with n_estimators=100, max_depth=6, learning_rate=0.1, and random_state=42, holding out 20% of the matched fragments as a validation set. The trained model was then applied per spectrum, predicting a per-peak Δ *m/z* from the same feature set evaluated at every centroid in the spectrum’s *m/z* array; the spectrum’s metadata features (precursor *m/z*, acquisition time, injection time, TIC, temperatures) were broadcast to all peaks, while fragment *m/z*, log_10_ intensity, and the space-charge neighborhood features were computed per peak. Corrected peaks were written as *m/z*_corrected = *m/z*_observed − Δ*m/z*_predicted. The recalibrated mzML preserved all original spectrum metadata, scan headers, and non-MS2 spectra, replacing only the MS2 *m/z* binary arrays; the file index and SHA-1 checksum were regenerated. The corrected mzML files were then searched with DIA-NN exactly as the uncorrected files. For every recalibration run MARS emitted a quality-control summary including pre- vs. post-recalibration Δ*m/z* histograms, signed-error heatmaps over (precursor *m/z*, retention time), feature-importance scores from the trained model, and per-run summary statistics (median signed error, interquartile range, fraction of peaks within target tolerance).

### Design of experiments

The DIA-NN search parameters were optimized with a custom design of experiments (DOE) generated in JMP Student Edition 19 (SAS Institute, Cary, NC). Nine parameters were screened: four continuous, the MS1, MS2, and calibration mass-accuracy tolerances (--mass-acc-ms1, --mass-acc, and --mass-acc-cal, each 700–1500 ppm) and the scan-window radius (--window, 5–15), and five categorical, MS1 exclusion (--no-ms1), interference removal (--int-removal), individual mass accuracy (--individual-mass-acc), individual windows (--individual-windows), and calibration type (--cal). Four of the categorical factors were binary, while calibration type comprised five levels (0, 1, 3, 5, and 7). Because a DSD cannot accommodate a five-level factor, a custom design was generated in its place. The fully balanced 50-run design was applied to the baseline (uncalibrated) gas-phase-fractionated data in DIA-NN, and the number of precursors identified at 1% FDR was taken as the response. Factor effects were estimated with a restricted maximum likelihood (REML) mixed model in JMP, and effects significant at α = 0.05 were carried forward.

## Results and Discussion

### Circumventing the Loss of Mass Accuracy

Performing DIA on a unit-resolution instrument is challenging because mass accuracy, the foundation of most DIA workflows on HRAM instruments, can no longer be relied upon. Without accurate mass, we substituted RT as the dominant orthogonal evidence used to confirm peptide identifications.^29^ We combined this with a peptide-centric search approach, which benefits from a reduced list of peptide queries, thereby restricting the hypothesis space in a way that typically yields more identifications at the same level of confidence by reducing the multiple-hypothesis penalty per query. Given these two constraints, the loss of precursor mass evidence and the penalty imposed by an unnecessarily large hypothesis space, we adopted a two-stage optimization pipeline (**Figure 1**) that first constrained the search space, applied post-acquisition mass-accuracy recalibration, and refined the corresponding spectral library via Carafe.^17^ DIA-NN parameters were then optimized further using a design of experiments (DOE). We then combined these analytical improvements with systematic optimization of the data acquisition, tuning IT, scan rate, scan range, AGC target, and CE.

**Figure 1.**
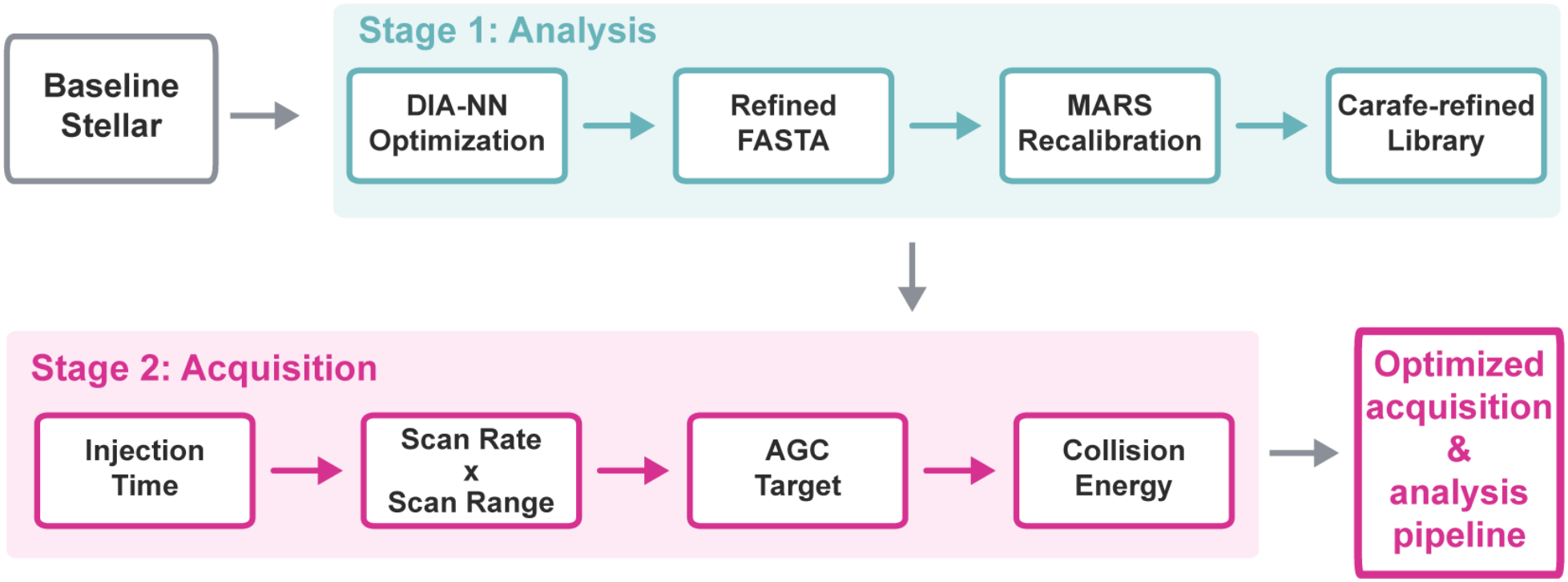
Two-stage workflow for closing the unit-resolution gap. Stage 1 refines the data analysis in four steps: DIA-NN parameter optimization, FASTA refinement, post-acquisition mass accuracy recalibration (MARS, mass accuracy recalibration system), and spectral library refinement (Carafe), with the DIA-NN optimization guided by a screening design. Stage 2 then optimizes data acquisition systematically across IT, scan rate, scan range, AGC target, and CE, yielding the final optimized acquisition and analysis pipeline.

GPF partitions the precursor space across discrete *m/z* ranges in separate injections, so that each injection surveys a fraction of the peptide population with correspondingly narrower isolation windows and a shorter cycle time. Given the difficulty of resolving DIA data acquired with wider isolation windows on a unit-resolution trap, where co-isolation compounds the loss of precursor mass evidence, we began with GPF to establish the optimization on a simpler sampling space before extending it to single-injection acquisition across *m/z* 400–900. Five 100 *m/z* windows spanning 400-900 *m/z* were acquired sequentially (**Figure S1**). The analysis refinement alone produced an approximately 3.2-fold increase in precursors identified, summed across the five GPF injections (**Figure 2A**).

**Figure 2.**
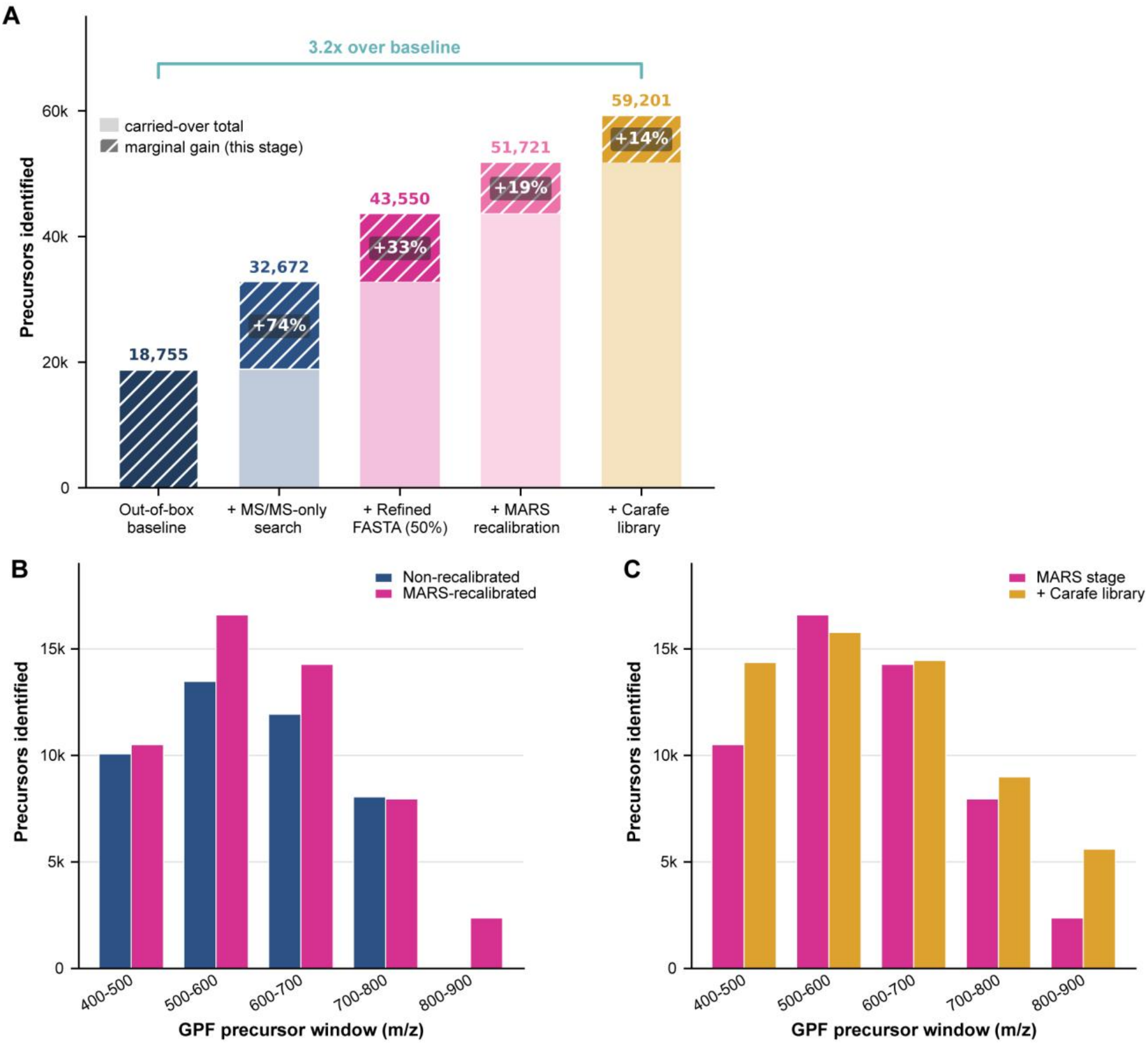
Stepwise analysis pipeline refinement. **A)** Quantity of precursors identified (summed across the five GPF windows) over five stages of optimization. **B)** Precursors identified per GPF window comparing uncalibrated spectra and spectra recalibrated by MARS. **C)** Grouped bar chart of precursors identified per GPF window following MARS recalibration versus the MARS and Carafe-refined library stage.

In improving the compatibility of peptide-centric software with unit resolution DIA datasets, we sought to evaluate what parameters were critical for performance. The most substantial improvement was observed by simply limiting the search to just MS2 spectra. On a linear ion trap, MS1 mass accuracy is exceptionally poor, and the selectivity gained in moving from MS1 to MS2 scans yields cleaner, more specific signal (**Figure S2**).^5, 30^ Thus, the identification gains from removing MS1 as a scoring input are grounded in the poor MS1 performance of the platform.

A second high-impact, low-effort change was at the level of the peptide database (+33%, **Figure 2A**). We constrained the search space by using an existing Orbitrap Astral measurement of the same sample as a sensitivity prior. Proteins with no high-intensity Astral peptide were judged unlikely to be detected on the Stellar and dropped, while retained proteins contributed their full sequence for *in silico* digestion (**Figure S3A**). We ranked Astral precursors by MS1 apex intensity, limiting our subsequent search space to the top 50% (**Figure S3B**). Because most proteins are represented by many peptides, this reduction still recovered most of the underlying proteome (**Figure S3C**). We chose 50% as the most aggressive cut that still preserved this coverage, declining the additional identifications that stricter cuts would have provided. Across filtering levels, the constrained databases matched or exceeded the identifications from the unfiltered whole-proteome baseline (**Figure S3D**), and the top-50% FASTA increased identifications in every GPF window relative to the unfiltered proteome (**Figure S3E**).

Post-acquisition mass recalibration is well-established in proteomics, largely at the precursor level via high-resolution mass analyzers. This has been achieved through several approaches, such as through nonlinear precursor recalibration ^31^, regression models,^32^ or *de novo* correction.^33^ To our knowledge, however, this is the first report of fragment-level recalibration on a nominal-mass ion trap that trains on the local ion environment of each peak, the regime a linear ion trap enters when scanned fast enough for DIA. We addressed this with the Mass Accuracy Recalibration System (MARS), a gradient-boosted per-peak *m/z* corrector. For each run, MARS matches spectral library fragments to observed centroids, trains a single model on the resulting mass errors, and applies its prediction to every centroid in the file, including peaks with no library match. Its inputs describe the acquisition (retention time, injection time, total ion current), the peak itself (fragment and precursor *m/z*, intensity), and each peak’s immediate neighborhood: summed ion current in 1 Th windows offset from the fragment *m/z*, both as absolute counts scaled by injection time and as ratios to the fragment’s own ion count. Feature importance is dominated by this local neighborhood, which accounts for 77% of model gain; the ion current one nominal mass above the fragment alone contributes 40%, and its ratio to the fragment a further 20% (**Figure S4A**). Fragment *m/z*, the sole variable in *de novo* low-resolution correction, contributes 15%, while every term describing run-level acquisition conditions (retention time, injection time and total ion current) together contributes under 3%. Through application of MARS, the median fragment mass error fell from −0.105 Th to −0.015 Th (**Figure S4B, C**). The correction is therefore resolved per peak and conditioned on local ion population rather than applied as a single per-file or per-spectrum offset, consistent with automatic gain control regulating the total trapped ion population while leaving the local ion density around any individual fragment uncontrolled.^34, 35^ Resolving the mass error by fragment intensity shows the same systematic offset across four orders of magnitude before recalibration and no residual intensity-dependent structure after it (**Figure S4D, E**). Notably, the fragment’s own intensity contributes almost nothing (0.007 of gain), indicating that the local ion environment, rather than the abundance of the individual peak, carries the mass error. The abundance of the individual peak does factor into the adjacent ratio parameter, however, meaning that the effect of a given number of adjacent ions dependends on the abundance of ions of interest. Similar effects have been reported in the ion cyclotron resonance literature.^36^ Recalibration increased the number of detected precursors, most notably at higher precursor *m/z*, where many had previously gone undetected (**Figure 2B**). MARS-recalibrated mzML files were subsequently used as inputs to the Carafe-based refined search.

Alongside search space, the second axis to consider is the mass error of the two instrument classes. The Orbitrap Astral typically maintains a median MS2 mass error of less than 10 ppm, while the ion trap exceeds 100 ppm (**Figure S5A**). Retention-time error, by contrast, is of the same order between the two instruments (**Figure S5B**). The implication is that a peptide-centric pipeline coupled to a modern retention-time predictor can substitute for the absolute mass accuracy the Stellar cannot provide. We evaluated this hypothesis directly by modelling the number of co-isolated precursors expected to yield interference-free transitions on each instrument class (**Figure S5C**). Without a retention-time filter, only Orbitrap settings of 60k or 100k resolving power deliver six fully clean transitions for the majority of peptides. With even a modest retention-time filter applied (**Figure S5D**), the landscape inverts, where an ion trap at 0.7 Th FWHM resolution recovers six interference-free transitions across a comparable peptide population. This is the analytical basis for the swap, in which time replaces mass accuracy as the dominant orthogonal axis. To capitalize on the retention time component, we employed Carafe, a program that builds and refines *in silico* spectral libraries for DIA data. This was shown previously to increase the number of peptides detected by DIA-NN, which was also observed within this work (**Figure 2C**).^17^ The cumulative gain from these four software-only steps was 3.2× over the out-of-box baseline.

### Leveraging Design of Experiments

While each of the four software adjustments was adopted using results from a single comparison, the 74% gain from removing MS1 alone raised the question of how much additional depth the remaining DIA-NN parameters could provide, and whether effects measured one at a time would hold when varied jointly. DOE offers a principled route through a large parameter space,^22, 37^ and definitive screening designs in particular reduce the run count needed to screen *n* factors from the 3^n^ of a full factorial to 2*n*+1.^20^ Because one factor, specifically the calibration type, required five levels that a definitive screening design cannot accommodate, we instead generated a custom design spanning nine factors (**Table 1**).

**Table 1:** Factor structure of the custom design used to systematically optimize the DIA-NN search parameters.

| **Continuous Factors<br>(low — center — high)** |  |  | **Categorical Factors<br>(on/off)** |
|---|---|---|---|
| MS2 mass acc. | 700 | 1500 ppm | no-MS1 |
| MS2 mass-acc cal. | 700 | 1500 ppm | interference-removal |
| MS1 mass acc. | 700 | 1500 ppm | individual mass-acc |
| Scan window radius | 5 | 15 | individual windows |
|  |  |  | calibration type |

We varied nine factors, four continuous (MS1 and MS2 mass-accuracy bounds, calibration mass accuracy, and scan-window radius) and five categorical (no MS1, interference removal, individual mass accuracy, individual windows, and calibration type), four of them binary and calibration type at five levels. We retained the no MS1 factor in the design even after our initial finding, so that its effect could be confirmed under JMP’s REML mixed model on a fully balanced 50-run custom design. Each mass-accuracy factor corresponds to a separate DIA-NN setting, the MS1 and MS2 search tolerances (--mass-acc-ms1 and --mass-acc) and the mass accuracy used during DIA-NN’s initial calibration (--mass-acc-cal), with the wide bounds chosen to accommodate the fragment-mass error of the trap. It should be noted that we report these tolerances in ppm because DIA-NN parameterizes mass accuracy in ppm, though ppm is an imperfect unit for a linear ion trap. Trap peak width increases only slightly with m/z across the scan range, whereas a ppm tolerance scales as its inverse, so a single ppm window maps to very different absolute widths at the low and high ends of the fragment range. For a representative peak width of 0.7 m/z, a constant-width tolerance corresponds to roughly 3,500 ppm at m/z 200 and 583 ppm at m/z 1200, a sixfold span across the 200–1200 m/z MS2 range. Six of the nine factors reached significance at α = 0.05 (**Figure S6A**), but their effect sizes span an order of magnitude and fall into two tiers. Two factors dominate, disabling the MS1 search (+22,390 precursors) and tightening the MS2 mass-accuracy bound from 1500 to 700 ppm (+22,163).

The remaining four factors were more subtle but still contributed additional precursors across the 50 runs, narrowing the scan-window radius from 15 to 5 (+6,856), disabling interference removal (+4,723), selecting calibration type 1 (+2,410), and tightening the calibration mass accuracy to 700 ppm (+2,108). Calibration type takes values of 0 (off), 1, 3, 5, and 7 (default), and each level produced a distinct response (**Figure S6B**), though the exact contribution of these values within the software are not specified. To keep the pipeline rigorous and well-defined, we carried forward only the two parameters responsible for the majority of the gains, elimination of MS1 scoring and a 700 ppm mass-accuracy threshold. In the acquisition experiments, this threshold was applied as the calibration mass accuracy, rather than as a fixed MS2 tolerance, as supplying a fixed MS2 tolerance disables DIA-NN’s automatic mass accuracy optimization. DIA-NN thus estimated the MS2 tolerance from the first run of each search based on the calibration threshold.

While the custom design resolved the DIA-NN search parameters, yielding gains of up to 22,390 precursors from a single factor, the acquisition parameters governing how ions are sampled remained at their default values. We therefore turned to the instrument itself, evaluating injection time, scan rate, MS2 scan range, automatic gain control (AGC) target, and collision energy (CE) to establish a complete framework for discovery proteomics on a linear ion trap (LIT).

### Optimization of Data Acquisition Parameters

After confirming that the automatic mode selected the longest IT that did not reduce the acquisition rate (**Figure S7**), we applied it for the remainder of the optimization. We evaluated MS2 scan rate versus scan range at an AGC target of 100%, with three replicates at each of nine combinations. Isolation windows of 8, 4 and 2 Th were paired with 67, 125 and 200 kDa/s respectively, giving 63, 125, and 250 windows per cycle, since a faster scan rate is what permits narrower windows at a fixed cycle time, so the comparison is between complete acquisition strategies rather than scan rate alone. Precursor and protein-group yield rose monotonically with scan rate at every scan range, with 200 kDa/s identifying 48,385 precursors over a 1,000 Da range against 28,515 at 67 kDa/s, an increase of 70% (**Figure 3A, B**). Widening the MS2 scan range range from 500 to 1,000 Da increased yield at all three rates, while extending to 1,250 Da gave no further gain in precursors at 67 or 200 kDa/s. Protein groups and precursors disagreed at the fastest rate, favoring 1,250 Da (5,834 versus 5,770) and 1,000 Da (48,385 versus 47,300) respectively, with a replicate standard deviation of at most 454 precursors. The three scan ranges are not concentric, with 500 Da covering *m/z* 400 to 900 while 1,000 and 1,250 Da begin at *m/z* 200, so the narrowest range also discards fragments below *m/z* 400. AGC saturation, or when AGC was met, moved in the opposite direction to yield, met in 83 to 89% of MS2 scans at 67 kDa/s but only 15 to 42% at 200 kDa/s (**Figure 3C**), since the injection time available at the faster rate is too short to accumulate the target ion population.

**Figure 3:**
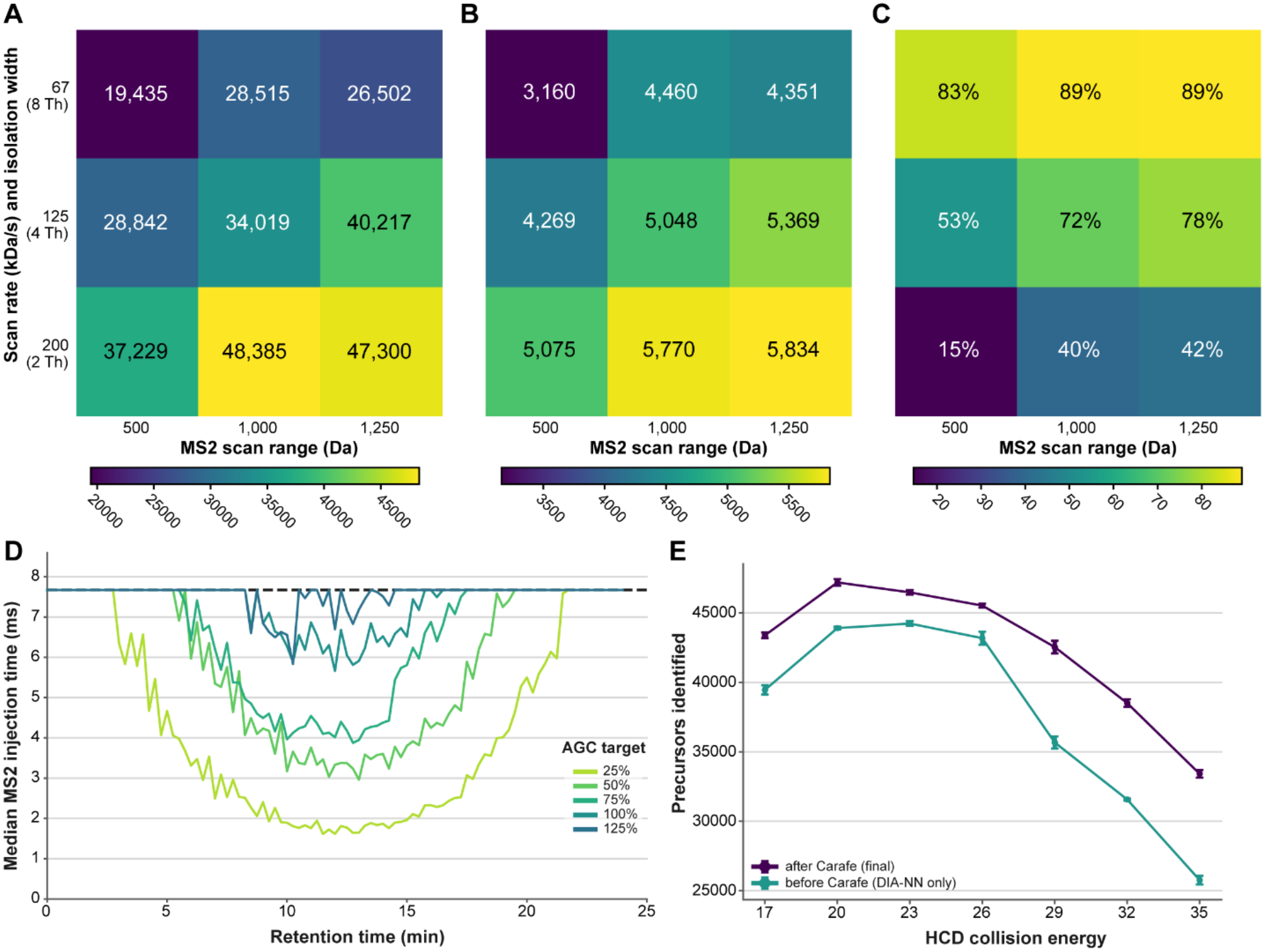
Linear ion trap parameter optimization. **(A)** Precursors identified, **(B)** protein groups, and **(C)** percentage of MS2 scans meeting the AGC target, across a combinatorial analysis of MS2 scan rate and scan range at an AGC target of 100%, mean of three replicates. **(D)** Median MS2 injection time across the 24-minute gradient at each AGC target, with the horizontal line marking the automatic injection-time value of 7.67 ms. Note, AGC targets of 150%, 175%, and 200% were never met during the course of the gradient, and thus not plotted. **(E)** Precursors identified as a function of HCD collision energy, before Carafe (DIA-NN only) and after Carafe library refinement (final); mean of three replicates.

Feature importance in the MARS calibration model shifts systematically with scan rate across all 27 runs (**Figure S8**). At 67 kDa/s the model draws primarily on fragment *m/z* (0.218) and the fragment’s own ion count (0.202), with features describing the surrounding ion environment accounting for 0.445 of total gain. This reverses at 200 kDa/s, where local ion-environment features account for 0.943, the integrated ion count in the window 0.5 to 1.5 Th above each fragment contributes 0.590, and fragment *m/z* and fragment ion count fall to 0.009 each. The shift accompanies a broadening of the uncalibrated error distribution from 0.134 to 0.174 Th.

Because AGC saturation fell so sharply at the fastest scan rate, we swept the AGC target from 25 to 200% at 200 kDa/s over a 1,000 Da range. Precursor yield rose from 43,593 at a target of 25% to 46,727 at 50%, then varied without trend between 45,767 and 48,583 across targets of 50% and above. Median MS2 injection time explains the plateau, saturating at the 7.67 ms automatic injection-time value, so beyond this point the instrument is limited by the time available to accumulate ions rather than by the target (**Figure 3D**). Uncalibrated fragment mass accuracy was unaffected across the eight-fold change in target (0.171 Th). We carried forward a target of 50%, which lies on this plateau.

Finally, we evaluated HCD collision energy across seven levels (17 to 35). In the final pipeline, precursor yield peaked at a collision energy of 20, identifying 47,186 precursors compared with 33,413 at a collision energy of 35, a difference of 41% (**Figure 3E**). The DIA-NN-only and Carafe-refined yields peaked at the same collision energy; the optimum was consistent before and after spectral-library refinement. We therefore selected a collision energy of 20 for the final method.

Having optimized the single-injection acquisition and analysis, we compared it with the GPF results. As illustrated previously, analysis optimization alone improved the precursors yielded in GPF analysis by over 3-fold. A similar increase was observed in single-injection acquisitions, rising from a baseline of approximately 17k precursors to over 48k precursors detected under these optimized conditions. For comparison, an Orbitrap Eclipse operated with the same LC conditions identified approximately 60.5k precursors (**Figure 4A**). At the protein level, this corresponds to 5,517 and 6,123 protein groups on the Stellar and Eclipse, respectively, substantially narrowing the gap from the 3,604 protein groups identified with the baseline Stellar method (**Figure 4B**). To confirm that this gain did not come at the expense of chromatographic sampling, we examined the number of points across the peak returned for each precursor; a median of nine points were collected per precursor (**Figure 4C**). Nine points across the peak have previously been shown to provide adequate sampling of the chromatographic peak and to minimize the average error observed with trapezoidal integration.^38^

**Figure 4:**
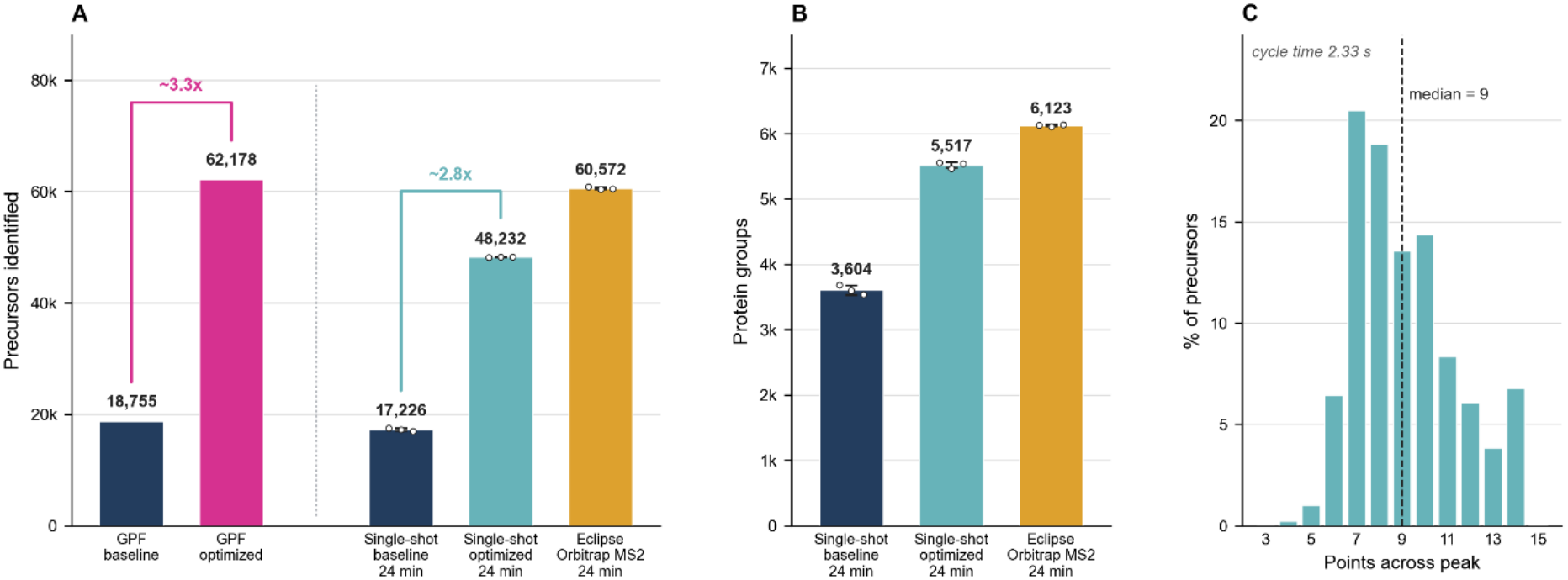
Identification depth of the optimized Stellar methods relative to an Orbitrap Eclipse. **A)** Precursors identified by GPF, summed across five 100-*m/z* fractions, searched with the baseline and optimized analysis settings, and by single injections (*m/z* 400–900) on a 24-min gradient with the baseline and optimized methods, alongside an Orbitrap Eclipse on a 24-min gradient. **B)** Protein groups detected by single-injection acquisition on the Stellar and Eclipse mass spectrometers. **C)** Points across the chromatographic peak acquired with the optimized, wide-window Stellar acquisition method. The denotation of “single-shot” refers to a single injection with 2 *m/z* isolation windows, while “GPF” is multiple injections with 1 *m/z* isolation windows.

To evaluate quantitative accuracy with the optimized method, we acquired a three-proteome mixture series in which human peptides were held at 50% while *E. coli* and yeast were varied reciprocally between 5 and 45% (**Figure 5A**). Human identifications were stable across the series, at 26,097 to 30,077 precursors and 3,936 to 4,371 protein groups, while *E. coli* identifications rose from 1,334 to 5,084 precursors and yeast identifications fell from 17,327 to 8,072 precursors as their share of the mixture changed (**Figure 5B, C**). For expected *E. coli* and yeast fold changes of 9, 4, and 1.5, the median log2 ratio of each species fell within 0.22 of the expected value, with human ratios centered within 0.03 of zero (**Figure 5D–F**). The largest offsets occurred at the 9-fold comparison, where the median yeast ratio was −2.95 against an expected −3.17 and the median *E. coli* ratio was 3.05 against 3.17, and the spread of *E. coli* ratios narrowed from a standard deviation of 0.66 at 9-fold to 0.24 at 1.5-fold. These results indicate that the optimized single-injection method recovers expected fold changes across a 1.5- to 9-fold range on a unit-resolution instrument, with median ratios within 0.22 log2 of their expected values and the constant human background centered on zero.

**Figure 5:**
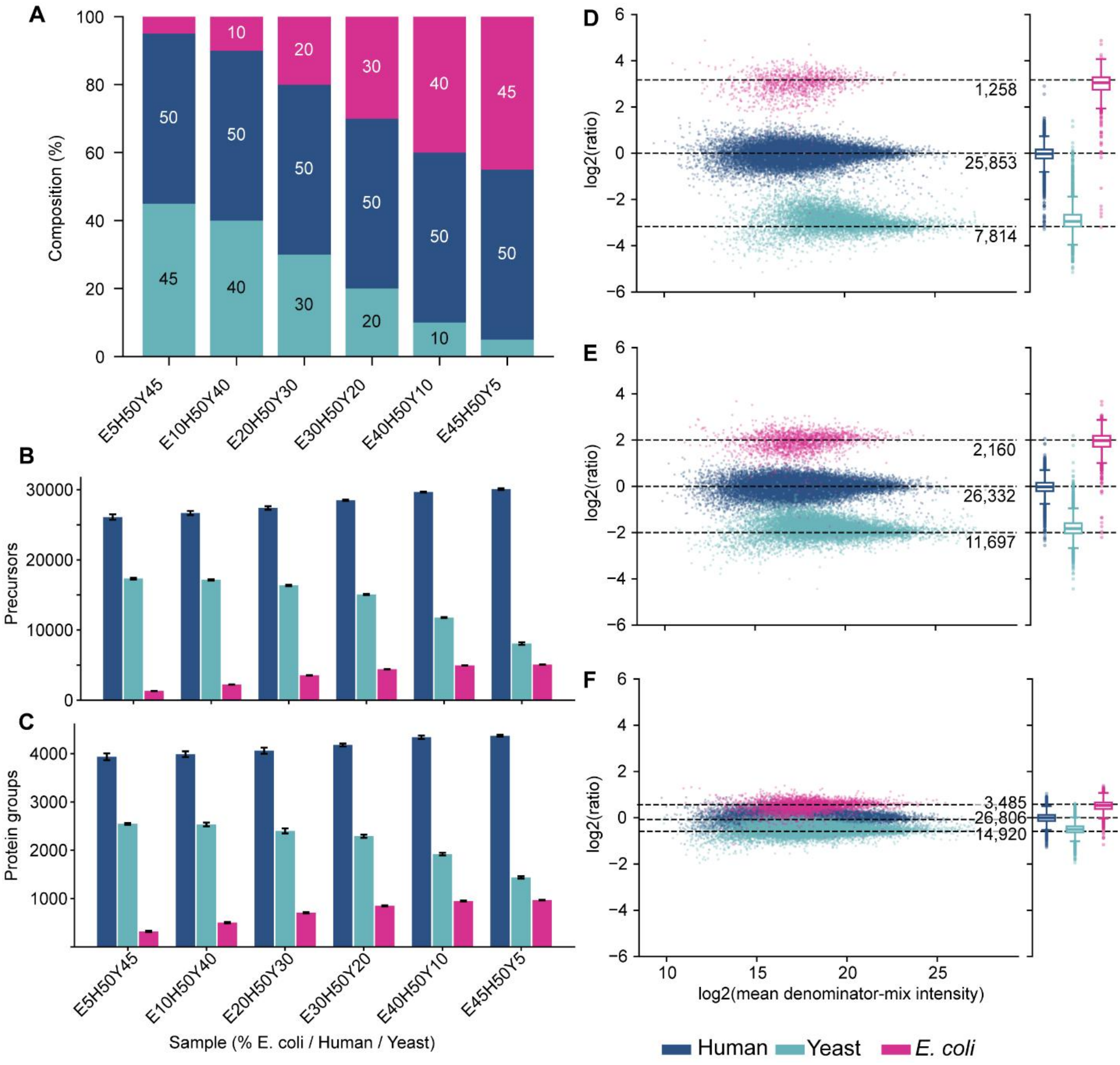
Quantitative accuracy of the optimized Stellar single-injection method on a three-proteome mixture. **A)** Composition of the six mixtures, in which human digest was held at 50% while the *E. coli* and yeast digests were varied reciprocally from 5 to 45%. **B)** Precursors and **C)** protein groups identified per species in each mixture (mean ± sample standard deviation). D–F) Log_2_(ratio) of DIA-NN normalized precursor intensity between two mixtures against the log_2_(mean intensity) in the denominator mixture, for expected *E. coli* and yeast fold changes of **D)** E45H50Y5 / E5H50Y45, **E)** E40H50Y10 / E10H50Y40, and **F)** E30H50Y20 / E20H50Y30. Dashed lines mark the expected log2 ratios, numbers give the precursors plotted for each species, and boxplots at right summarize each species distribution.

## Discussion

Arguably the limitation for integrating LIT instrumentation into discovery proteomics DIA pipelines is the absence of accurate mass- a stark departure from most approaches in the field today. Mass accuracy is heavily emphasized in current workflows because DDA and DIA analysis pipelines have largely taken a spectrum-centric approach, scoring each spectrum against the full set of candidate peptides. Peptide-centric searches provide an alternative, restricting the search to a defined set of peptides of interest.^14^ Because peptide-centric searches match peptides to spectra rather than spectra to candidate peptides, the choice of search space is disproportionately consequential; every irrelevant peptide carried into the database costs identifications by inflating the multiple-hypothesis correction.^14^ Thus, false-positive identifications can be minimized by utilizing priors, a concept widely used in proteogenomics, wherein transcriptomics is integrated as a prior to inform the search space for proteomics.^39^ In this work, we analyzed the same sample on an Orbitrap Astral and a Stellar LIT, using the Astral to inform what we searched for in the Stellar data, which returned a 33% improvement in number of precursors identified compared to a traditional proteome-wide search. While access to an instrument with accurate mass provides an effective means to refine the search space, we contend that using a tailored, sample-specific proteome, for example searching the HeLa proteome (~14,200 proteins),^40^ would be an effective alternative.

GPF has been applied previously on unit-resolution instruments to build chromatogram libraries for the creation of parallel-reaction monitoring (PRM) assays, offering sampling depth that is overlooked in wider-window acquisitions.^41^ We evaluated the use of GPFs in a two-stage optimization, first refining the DIA-NN analysis pipeline using a DOE screen and subsequently optimizing the Stellar acquisition parameters systematically. The largest single gain came from a parameter change that is unintuitive on an HRAM instrument—excluding MS1 spectra from the DIA-NN search entirely (**Table S3**). From a purely technical standpoint, MS1 precursors are not necessary for identifying or quantifying peptides from DIA spectra.^42^ Accurate mass MS1 information can nonetheless help resolve interference, and is used for this purpose by software such as Spectronaut.^43^ It has also been paired with MS2 to extract quantitative information, with the two levels serving as technical replicates. Huang, et al. illustrated, however, that MS1 contributes positively to quantification only at an MS1 resolution of 120,000 or higher on an Orbitrap.^42^ The inaugural DIA-NN report describes a final scoring model built from 73 features, 6 of which capture ion co-elution at the MS1 level.^11^ Together, the systematic optimization confirmed that the MS1 dimension carries no usable information on a unit-resolution trap, while the fragment dimension rewards a tolerance narrow enough to exclude noise yet wide enough to accommodate the trap’s intrinsic fragment-mass error. Even at 700 ppm, a tolerance far wider than those used on HRAM instruments, MS2 mass accuracy remained one of the strongest levers, consistent with its heavy representation among the features of the DIA-NN scoring model.^11^ We found this observation supported by another feature highlighted in the DOE results, which evaluated the use of interference removal within the DIA-NN settings. DIA-NN flags disabling interference removal as not recommended, yet doing so recovered precursors on the unit-resolution trap, where the algorithm treats fragments shared by co-isolated precursors as ambiguous and discards otherwise usable signal.

In more broadly used Orbitrap and TOF instruments, ion selectivity is achieved after isolation, wherein interfering fragments are resolved by HRAM. By contrast, a LIT is selective at the isolation stage, rather than at MS2, underscoring the importance of selecting the appropriate isolation-window width. Scan rate, isolation window width, cycle time, and points-across-the-peak are further intertwined, and the trap itself is space-charge-limited, requiring special consideration when selecting an AGC target and ion injection time. Indeed, the primary advantage of the LIT is the acquisition rate; the Stellar acquires MS2 spectra at rates up to 200 kDa/s,^9^ or 200 Hz across a 200-1200 *m/z* MS2 scan range, comparable to or exceeding the acquisition speed which distinguished the Orbitrap Astral at its release.^44^ Three MS2 acquisition rates are selectable, 67, 125, and 200 kDa/s, with 125 kDa/s as the default.^9^ The acquisition rate refers to the rate at which ions are ejected from the trap to generate that mass spectrum, with faster rates corresponding to lower resolving power but faster spectral acquisition rates. A faster acquisition rate shortens the time required to scan out a given mass range, at 0.015, 0.008, and 0.005 ms per Da respectively, which limits the injection time that can be accommodated before the acquisition rate is compromised, so mass range, acquisition rate and injection time are coupled. The instrument accepts either a fixed maximum injection time or an automatic selection, in which the longest injection time that does not reduce the acquisition rate is derived from the scan range and rate.^9^ We probed these interactions further by applying MARS for mass recalibration. We determined that, at 200 kDa/s, the mass error largely depends less on where a fragment falls on the mass axis and more on what is measured alongside it, consistent with broader peaks overlapping and displacing one another’s centroids.

Together, this methodical optimization of data acquisition and analysis provides a framework for integrating discovery DIA proteomics with a modern, unit-resolution LIT, optimizing data analysis and acquisition together, increasing identifications 2.8-fold, to 48,232 precursors (5,517 protein groups), from a single 24-min injection with 2-Th isolation windows. The largest analysis gains came from changes that remove or correct mass information the trap cannot measure accurately, disabling MS1 scoring, constraining the search space with an orthogonal prior, and recalibrating each fragment against its local ion environment, so that retention time and fragment pattern carry more of the identification confidence. On the acquisition side, the fastest scan rate paired with the narrowest isolation windows gave the highest yield, consistent with selectivity on a LIT determined by isolation rather than at MS2. Per hour of acquisition, the optimized method identified 120,579 precursors against 116,652 on an Orbitrap Eclipse with Orbitrap MS2 detection, and it recovered expected ratios within 0.22 log2 across a three-proteome mixture. Given the lower relative cost of LIT instrumentation, these results broaden access to discovery-scale DIA proteomics beyond laboratories equipped with HRAM platforms. Future work will compare beam-type and resonance collision-induced dissociation on the LIT and extend the method to other sample types.

## Data Availability

Instrument raw files, database search results, and Skyline files are available on Panorama at https://panoramaweb.org/maccoss-stellar-dia.url, and at the ProteomeXchange identifier PXD089680. Code for statistical analysis and plotting is available on GitHub (https://github.com/uw-maccosslab/Manuscript_Stellar_DIA_Optimization). The MARS codebase is freely available at https://github.com/maccoss/mars.

## Conflicts of interest

The MacCoss Lab at the University of Washington has a sponsored research agreement with Thermo Fisher Scientific, the manufacturer of the mass spectrometry instrumentation used in this research. Additionally, MJM is a paid consultant for Thermo Fisher Scientific. DLP, PMR, and LRH are employees of Thermo Fisher Scientific.

## Acknowledgements

This work was supported in part by National Institutes of Health grants R24 GM141156, U01 DK137097, P30 AG013280, T32 AG066574, and the National Science Foundation Graduate Research Fellowship Program (Grant No. DGE-2140004, B.W.). L.F. was supported in-part by the Schmidt Science Postdoctoral Fellowship.

## Notes

https://panoramaweb.org/maccoss-stellar-dia.url

https://github.com/uw-maccosslab/Manuscript_Stellar_DIA_Optimization

## References

(1) Venable, J. D.; Dong, M. Q.; Wohlschlegel, J.; Dillin, A.; Yates, J. R. Automated approach for quantitative analysis of complex peptide mixtures from tandem mass spectra. Nat Methods 2004, 1 (1), 39–45. DOI: 10.1038/nmeth705.

(2) Panchaud, A.; Scherl, A.; Shaffer, S. A.; von Haller, P. D.; Kulasekara, H. D.; Miller, S. I.; Goodlett, D. R. Precursor Acquisition Independent From Ion Count: How to Dive Deeper into the Proteomics Ocean. Analytical Chemistry 2009, 81 (15), 6481–6488. DOI: 10.1021/ac900888s.

(3) Olsen, J. V.; Schwartz, J. C.; Griep-Raming, J.; Nielsen, M. L.; Damoc, E.; Denisov, E.; Lange, O.; Remes, P.; Taylor, D.; Splendore, M.;, et al. A dual pressure linear ion trap Orbitrap instrument with very high sequencing speed. Mol Cell Proteomics 2009, 8 (12), 2759–2769. DOI: 10.1074/mcp.M900375-MCP200.

(4) Gillet, L. C.; Navarro, P.; Tate, S.; Rost, H.; Selevsek, N.; Reiter, L.; Bonner, R.; Aebersold, R. Targeted data extraction of the MS/MS spectra generated by data-independent acquisition: a new concept for consistent and accurate proteome analysis. Mol Cell Proteomics 2012, 11 (6), O111 016717. DOI: 10.1074/mcp.O111.016717.

(5) Phlairaharn, T.; Ye, Z.; Krismer, E.; Pedersen, A. K.; Pietzner, M.; Olsen, J. V.; Schoof, E. M.; Searle, B. C. Optimizing Linear Ion-Trap Data-Independent Acquisition toward Single-Cell Proteomics. Anal Chem 2023, 95 (26), 9881–9891. DOI: 10.1021/acs.analchem.3c00842.

(6) Phlairaharn, T.; Gregoire, S.; Woltereck, L. R.; Petrosius, V.; Furtwangler, B.; Searle, B. C.; Schoof, E. M. High Sensitivity Limited Material Proteomics Empowered by Data-Independent Acquisition on Linear Ion Traps. J Proteome Res 2022, 21 (11), 2815–2826. DOI: 10.1021/acs.jproteome.2c00376.

(7) Borras, E.; Pastor, O.; Sabido, E. Use of Linear Ion Traps in Data-Independent Acquisition Methods Benefits Low-Input Proteomics. Anal Chem 2021, 93 (34), 11649–11653. DOI: 10.1021/acs.analchem.1c01885.

(8) Elias, J. E.; Gygi, S. P. Target-decoy search strategy for increased confidence in large-scale protein identifications by mass spectrometry. Nat Methods 2007, 4 (3), 207–214. DOI: 10.1038/nmeth1019.

(9) Remes, P. M.; Jacob, C. C.; Heil, L. R.; Shulman, N.; MacLean, B. X.; MacCoss, M. J. Hybrid Quadrupole Mass Filter-Radial Ejection Linear Ion Trap and Intelligent Data Acquisition Enable Highly Multiplex Targeted Proteomics. J Proteome Res 2024, 23 (12), 5476–5486. DOI: 10.1021/acs.jproteome.4c00599.

(10) Shannon, A. E.; Teodorescu, R. N.; Song, N. J.; Heil, L. R.; Jacob, C. C.; Remes, P. M.; Li, Z.; Rubinstein, M. P.; Searle, B. C. Rapid assay development for low input targeted proteomics using a versatile linear ion trap. Nat Commun 2025, 16 (1), 3794. DOI: 10.1038/s41467-025-58757-8.

(11) Demichev, V.; Messner, C. B.; Vernardis, S. I.; Lilley, K. S.; Ralser, M. DIA-NN: neural networks and interference correction enable deep proteome coverage in high throughput. Nat Methods 2020, 17 (1), 41–44. DOI: 10.1038/s41592-019-0638-x.

(12) Searle, B. C.; Pino, L. K.; Egertson, J. D.; Ting, Y. S.; Lawrence, R. T.; MacLean, B. X.; Villen, J.; MacCoss, M. J. Chromatogram libraries improve peptide detection and quantification by data independent acquisition mass spectrometry. Nat Commun 2018, 9 (1), 5128. DOI: 10.1038/s41467-018-07454-w.

(13) Ting, Y. S.; Egertson, J. D.; Payne, S. H.; Kim, S.; MacLean, B.; Kall, L.; Aebersold, R.; Smith, R. D.; Noble, W. S.; MacCoss, M. J. Peptide-Centric Proteome Analysis: An Alternative Strategy for the Analysis of Tandem Mass Spectrometry Data. Mol Cell Proteomics 2015, 14 (9), 2301–2307. DOI: 10.1074/mcp.O114.047035.

(14) Noble, W. S. Mass spectrometrists should search only for peptides they care about. Nat Methods 2015, 12 (7), 605–608. DOI: 10.1038/nmeth.3450.

(15) Gessulat, S.; Schmidt, T.; Zolg, D. P.; Samaras, P.; Schnatbaum, K.; Zerweck, J.; Knaute, T.; Rechenberger, J.; Delanghe, B.; Huhmer, A.;, et al. Prosit: proteome-wide prediction of peptide tandem mass spectra by deep learning. Nat Methods 2019, 16 (6), 509–518. DOI: 10.1038/s41592-019-0426-7.

(16) Zeng, W. F.; Zhou, X. X.; Willems, S.; Ammar, C.; Wahle, M.; Bludau, I.; Voytik, E.; Strauss, M. T.; Mann, M. AlphaPeptDeep: a modular deep learning framework to predict peptide properties for proteomics. Nat Commun 2022, 13 (1), 7238. DOI: 10.1038/s41467-022-34904-3.

(17) Wen, B.; Hsu, C.; Shteynberg, D.; Zeng, W. F.; Riffle, M.; Chang, A.; Mudge, M.; Nunn, B. L.; MacLean, B. X.; Berg, M. D.;, et al. Carafe enables high quality in silico spectral library generation for data-independent acquisition proteomics. bioRxiv 2025. DOI: 10.1101/2024.10.15.618504.

(18) Wen, B.; Paez, J. S.; Hsu, C.; Canzani, D.; Chang, A.; Shulman, N.; MacLean, B. X.; Berg, M. D.; Villen, J.; Fondrie, W. E.;, et al. Carafe2 enables high quality in silico spectral library generation for timsTOF data-independent acquisition proteomics. bioRxiv 2026. DOI: 10.64898/2026.03.27.714846.

(19) Ekvall, M.; Truong, P.; Gabriel, W.; Wilhelm, M.; Kall, L. Prosit Transformer: A transformer for Prediction of MS2 Spectrum Intensities. J Proteome Res 2022, 21 (5), 1359–1364. DOI: 10.1021/acs.jproteome.1c00870.

(20) Jones, B.; Nachtsheim, C. J. A Class of Three-Level Designs for Definitive Screening in the Presence of Second-Order Effects. Journal of Quality Technology 2011, 43 (1), 1–15. DOI: 10.1080/00224065.2011.11917841.

(21) Bruderer, R.; Bernhardt, O. M.; Gandhi, T.; Xuan, Y.; Sondermann, J.; Schmidt, M.; Gomez-Varela, D.; Reiter, L. Optimization of Experimental Parameters in Data-Independent Mass Spectrometry Significantly Increases Depth and Reproducibility of Results. Mol Cell Proteomics 2017, 16 (12), 2296–2309. DOI: 10.1074/mcp.RA117.000314.

(22) Phetsanthad, A.; Carr, A. V.; Fields, L.; Li, L. Definitive Screening Designs to Optimize Library-Free DIA-MS Identification and Quantification of Neuropeptides. J Proteome Res 2023, 22 (5), 1510–1519. DOI: 10.1021/acs.jproteome.3c00088.

(23) Fields, L.; Vu, N. Q.; Dang, T. C.; Yen, H. C.; Ma, M.; Wu, W.; Gray, M.; Li, L. EndoGenius: Optimized Neuropeptide Identification from Mass Spectrometry Datasets. J Proteome Res 2024, 23 (8), 3041–3051. DOI: 10.1021/acs.jproteome.3c00758.

(24) Hsu, C.; Shulman, N.; Stewart, H. I.; Petzoldt, J.; Pashkova, A.; Plubell, D. L.; Denisov, E.; Hagedorn, B.; Damoc, N. E.; MacLean, B. X.;, et al. Evaluation of a Prototype Orbitrap Astral Zoom Mass Spectrometer for Quantitative Proteomics horizontal line Beyond Identification Lists. J Proteome Res 2025, 24 (11), 5742–5754. DOI: 10.1021/acs.jproteome.5c00593.

(25) Batth, T. S.; Tollenaere, M. X.; Ruther, P.; Gonzalez-Franquesa, A.; Prabhakar, B. S.; Bekker-Jensen, S.; Deshmukh, A. S.; Olsen, J. V. Protein Aggregation Capture on Microparticles Enables Multipurpose Proteomics Sample Preparation. Mol Cell Proteomics 2019, 18 (5), 1027–1035. DOI: 10.1074/mcp.TIR118.001270.

(26) Hughes, C. S.; Moggridge, S.; Muller, T.; Sorensen, P. H.; Morin, G. B.; Krijgsveld, J. Single-pot, solid-phase-enhanced sample preparation for proteomics experiments. Nat Protoc 2019, 14 (1), 68–85. DOI: 10.1038/s41596-018-0082-x.

(27) Guzman, U. H.; Martinez-Val, A.; Ye, Z.; Damoc, E.; Arrey, T. N.; Pashkova, A.; Renuse, S.; Denisov, E.; Petzoldt, J.; Peterson, A. C.;, et al. Ultra-fast label-free quantification and comprehensive proteome coverage with narrow-window data-independent acquisition. Nat Biotechnol 2024, 42 (12), 1855–1866. DOI: 10.1038/s41587-023-02099-7.

(28) Frankenfield, A. M.; Ni, J.; Ahmed, M.; Hao, L. Protein Contaminants Matter: Building Universal Protein Contaminant Libraries for DDA and DIA Proteomics. J Proteome Res 2022, 21 (9), 2104–2113. DOI: 10.1021/acs.jproteome.2c00145.

(29) Bruderer, R.; Bernhardt, O. M.; Gandhi, T.; Reiter, L. High-precision iRT prediction in the targeted analysis of data-independent acquisition and its impact on identification and quantitation. Proteomics 2016, 16 (15-16), 2246–2256. DOI: 10.1002/pmic.201500488.

(30) Wang, X.; Shen, S.; Rasam, S. S.; Qu, J. MS1 ion current-based quantitative proteomics: A promising solution for reliable analysis of large biological cohorts. In Mass Spectrometry Reviews, John Wiley and Sons Inc.: 2019; Vol. 38, pp 461–482.

(31) Cox, J.; Mann, M. MaxQuant enables high peptide identification rates, individualized p.p.b.-range mass accuracies and proteome-wide protein quantification. Nat Biotechnol 2008, 26 (12), 1367–1372. DOI: 10.1038/nbt.1511.

(32) Petyuk, V. A.; Jaitly, N.; Moore, R. J.; Ding, J.; Metz, T. O.; Tang, K.; Monroe, M. E.; Tolmachev, A. V.; Adkins, J. N.; Belov, M. E.;, et al. Elimination of systematic mass measurement errors in liquid chromatography-mass spectrometry based proteomics using regression models and a partial knowledge of the sample content. Analytical Chemistry 2008, 80 (3), 693–706. DOI: 10.1021/ac701863d.

(33) Egertson, J. D.; Eng, J. K.; Bereman, M. S.; Hsieh, E. J.; Merrihew, G. E.; MacCoss, M. J. De novo correction of mass measurement error in low resolution tandem MS spectra for shotgun proteomics. J Am Soc Mass Spectrom 2012, 23 (12), 2075–2082. DOI: 10.1007/s13361-012-0482-z.

(34) Cox, K. A.; Cleven, C. D.; Cooks, R. G. Mass Shifts and Local Space-Charge Effects Observed in the Quadrupole Ion-Trap at Higher Resolution. International Journal of Mass Spectrometry and Ion Processes 1995, 144 (1-2), 47–65. DOI: Doi 10.1016/0168-1176(95)04152-B.

(35) Qiao, H.; Gao, C.; Mao, D.; Konenkov, N.; Douglas, D. J. Space-charge effects with mass-selective axial ejection from a linear quadrupole ion trap. Rapid Commun Mass Spectrom 2011, 25 (23), 3509–3520. DOI: 10.1002/rcm.5255.

(36) Gorshkov, M. V.; Marshall, A. G.; Nikolaev, E. N. Analysis and elimination of systematic errors originating from coulomb mutual interaction and image charge in Fourier transform ion cyclotron resonance precise mass difference measurements. J Am Soc Mass Spectrom 1993, 4 (11), 855–868. DOI: 10.1016/1044-0305(93)87003-U.

(37) Aburaya, S.; Aoki, W.; Minakuchi, H.; Ueda, M. Definitive screening design enables optimization of LC-ESI-MS/MS parameters in proteomics. Biosci Biotechnol Biochem 2017, 81 (12), 2237–2243. DOI: 10.1080/09168451.2017.1391685.

(38) Pino, L. K.; Just, S. C.; MacCoss, M. J.; Searle, B. C. Acquiring and Analyzing Data Independent Acquisition Proteomics Experiments without Spectrum Libraries. Mol Cell Proteomics 2020, 19 (7), 1088–1103. DOI: 10.1074/mcp.P119.001913.

(39) Miller, R. M.; Smith, L. M. Overview and considerations in bottom-up proteomics. Analyst 2023, 148 (3), 475–486. DOI: 10.1039/d2an01246d.

(40) Bekker-Jensen, D. B.; Kelstrup, C. D.; Batth, T. S.; Larsen, S. C.; Haldrup, C.; Bramsen, J. B.; Sorensen, K. D.; Hoyer, S.; Orntoft, T. F.; Andersen, C. L.;, et al. An Optimized Shotgun Strategy for the Rapid Generation of Comprehensive Human Proteomes. Cell Syst 2017, 4 (6), 587–599 e584. DOI: 10.1016/j.cels.2017.05.009.

(41) Plubell, D. L.; Huang, E.; Spencer, S. E.; Poston, K. L.; Montine, T. J.; MacCoss, M. J. Data Independent Acquisition to Inform the Development of Targeted Proteomics Assays Using a Triple Quadrupole Mass Spectrometer. J Proteome Res 2025, 24 (6), 2885–2891. DOI: 10.1021/acs.jproteome.5c00016.

(42) Huang, T.; Bruderer, R.; Muntel, J.; Xuan, Y.; Vitek, O.; Reiter, L. Combining Precursor and Fragment Information for Improved Detection of Differential Abundance in Data Independent Acquisition. Mol Cell Proteomics 2020, 19 (2), 421–430. DOI: 10.1074/mcp.RA119.001705.

(43) Bruderer, R.; Bernhardt, O. M.; Gandhi, T.; Miladinovic, S. M.; Cheng, L. Y.; Messner, S.; Ehrenberger, T.; Zanotelli, V.; Butscheid, Y.; Escher, C.;, et al. Extending the limits of quantitative proteome profiling with data-independent acquisition and application to acetaminophen-treated three-dimensional liver microtissues. Mol Cell Proteomics 2015, 14 (5), 1400–1410. DOI: 10.1074/mcp.M114.044305.

(44) Stewart, H. I.; Grinfeld, D.; Giannakopulos, A.; Petzoldt, J.; Shanley, T.; Garland, M.; Denisov, E.; Peterson, A. C.; Damoc, E.; Zeller, M.;, et al. Parallelized Acquisition of Orbitrap and Astral Analyzers Enables High-Throughput Quantitative Analysis. Anal Chem 2023, 95 (42), 15656–15664. DOI: 10.1021/acs.analchem.3c02856.

