## Supporting Information for "Reconsidering Unit Resolution: High-Performance DIA on an Ion Trap MS"

Email: maccoss@uw.edu



Figure S1: GPF acquisition schematic

Figure S2: Representative peptide elution profiles

Figure S3: Search space filtering strategies

Figure S4: Post-acquisition mass accuracy recalibration

Figure S5: Comparison of mass accuracy in Orbitrap and LIT instruments

Figure S6: DSD significant effects

Figure S7: Automatic injection time evaluation

Figure S8: XGBoost feature importance

Table S1: DIA parameters for each experiment

Table S2: Features used in MARS

Table S3: DIA-NN parameters

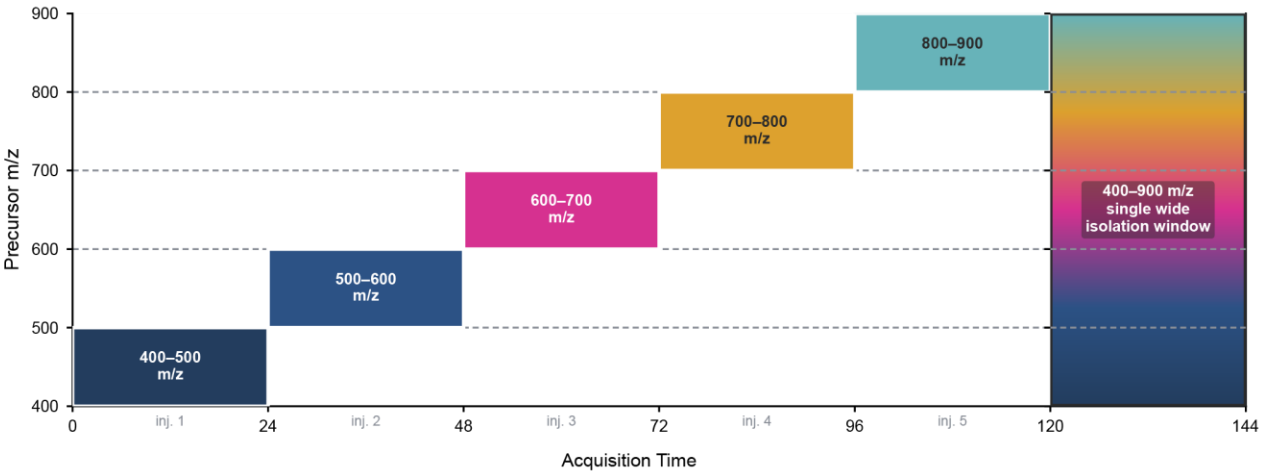


**Figure S1:** Schematic of GPF acquisition. Rather than surveying a large precursors space (i.e., 400-900 *m/z*) with larger isolation windows, data can be acquired in sequential 100 *m/z* precursor increments enabling use of smaller, 1 *m/z* isolation windows.

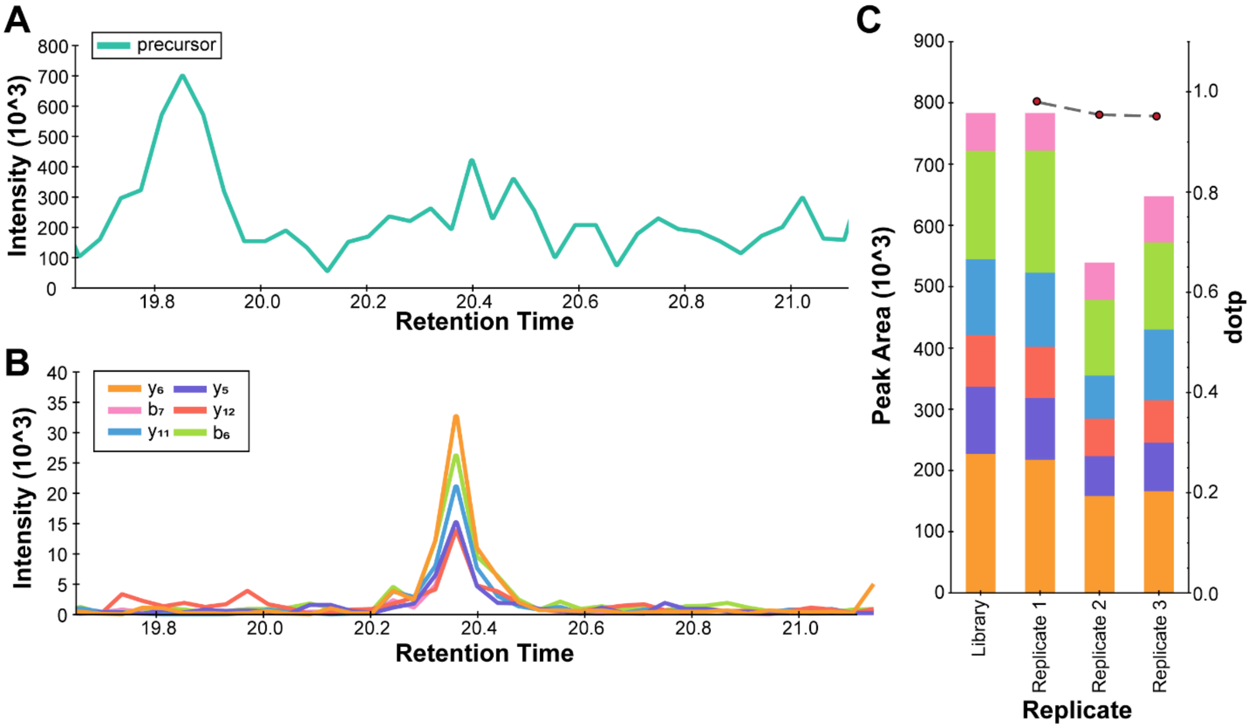


**Figure S2:** Elution profile for peptide TPLEQEIFNLLHK from protein UTP14C observed at the 527.9594 *m/z* (+3) precursor. Profile for the **(A)** Precursor ion profile and **(B)** corresponding fragment ion profiles. **(C)** Peak area across three replicates, stacked by fragment ion, with the library reference at left; red markers give the dot product (dotp) to the library. Panels A and B show the elution profile of replicate 3.

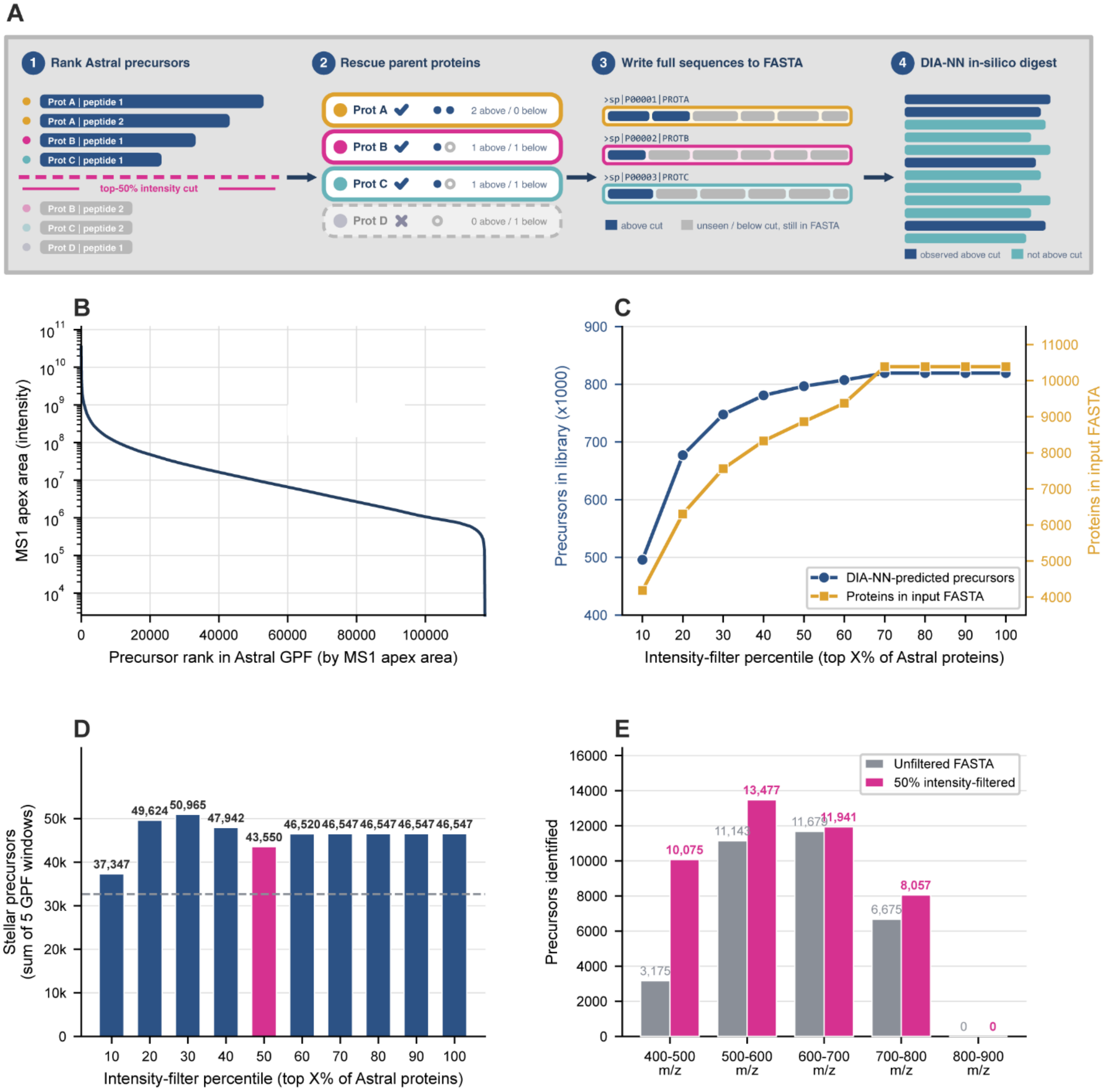


**Figure S3:** Astral-precursor intensity ranking used to construct an intensity-informed input FASTA for DIA-NN searches of the Stellar GPF data, shown across four panels. **(A)** Schematic of filtering approach. **(B)** Precursor-intensity-vs-rank curve from a matched Astral GPF DIA-NN report: linear x axis is precursor rank ordered by MS1 apex area; log y axis is MS1 apex area. The five highest-intensity peptides are annotated with sequence and mapped protein, and a vertical line marks the 50% intensity-rank operating point. **(C)** Two-axis line plot of library size versus intensity-filter percentile (top X% of Astral proteins retained): left axis (blue circles) is DIA-NN-predicted precursors in thousands; right axis (gold squares) is the number of proteins in the input FASTA; a dashed vertical line marks the 50% operating point. **(D)** Bar chart of Stellar precursors identified (summed across the five GPF windows) per intensity-filter percentile, with the 50% bar highlighted and a dashed reference line at the MS/MS-only unfiltered-FASTA baseline. **(E)** Grouped bars per

GPF window (400-500, 500-600, 600-700, 700-800, 800-900 *m/z*) comparing unfiltered FASTA against the 50% intensity-filtered FASTA, each bar labeled with its precursor count.

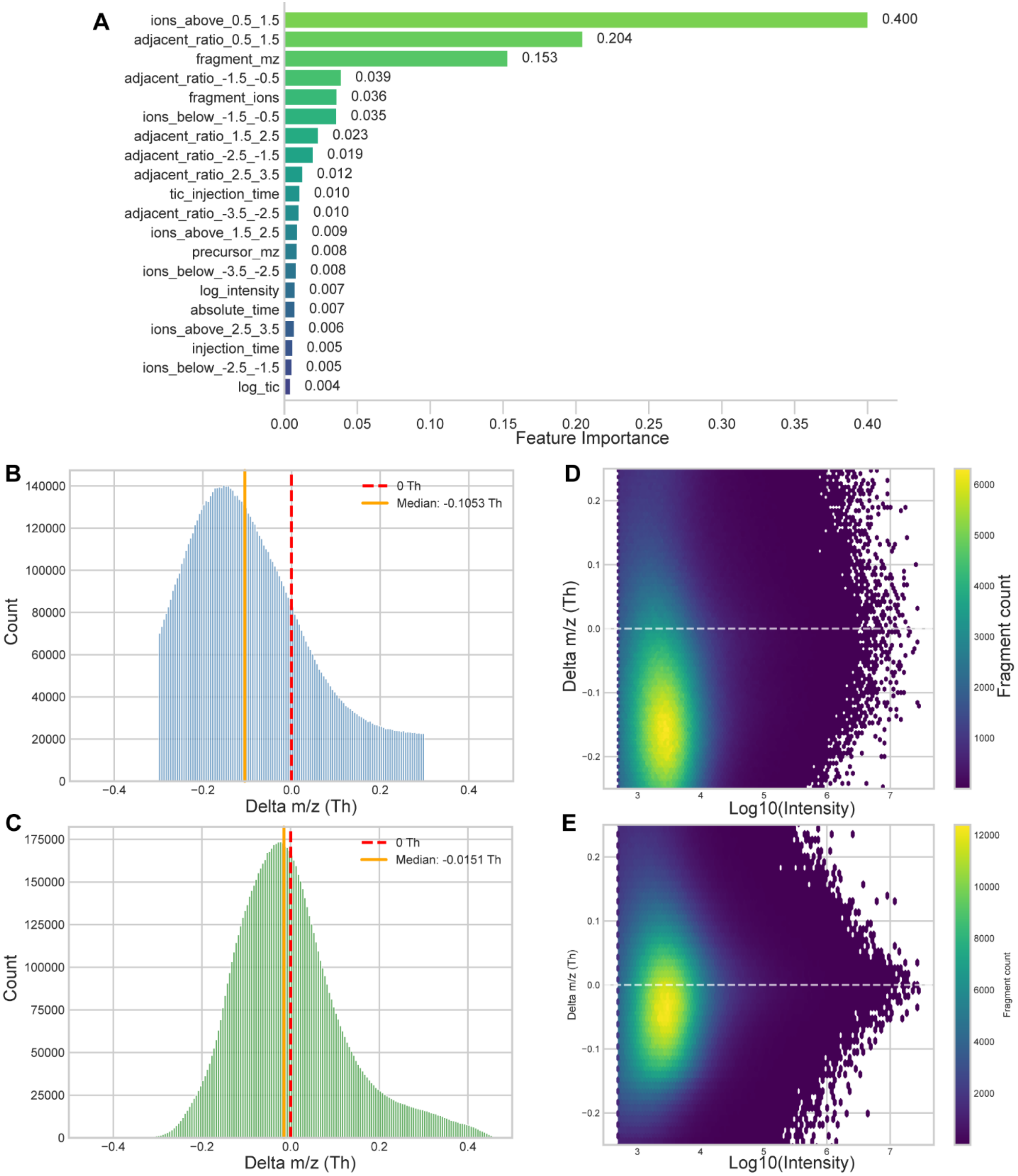


**Figure S4: Mass accurarcy recalibration system (MARS). (A)** Ranked feature importance (gain) of the MARS model. Fragment mass error ($\Delta m/z$, Th) **(B)** before and **(C)** after recalibration, with the median marked (−0.1053 and −0.0151 Th; 0 Th dashed). Density of fragment mass error against fragment-ion intensity ($\log_{10}$) **(D)** before and **(E)** after recalibration.

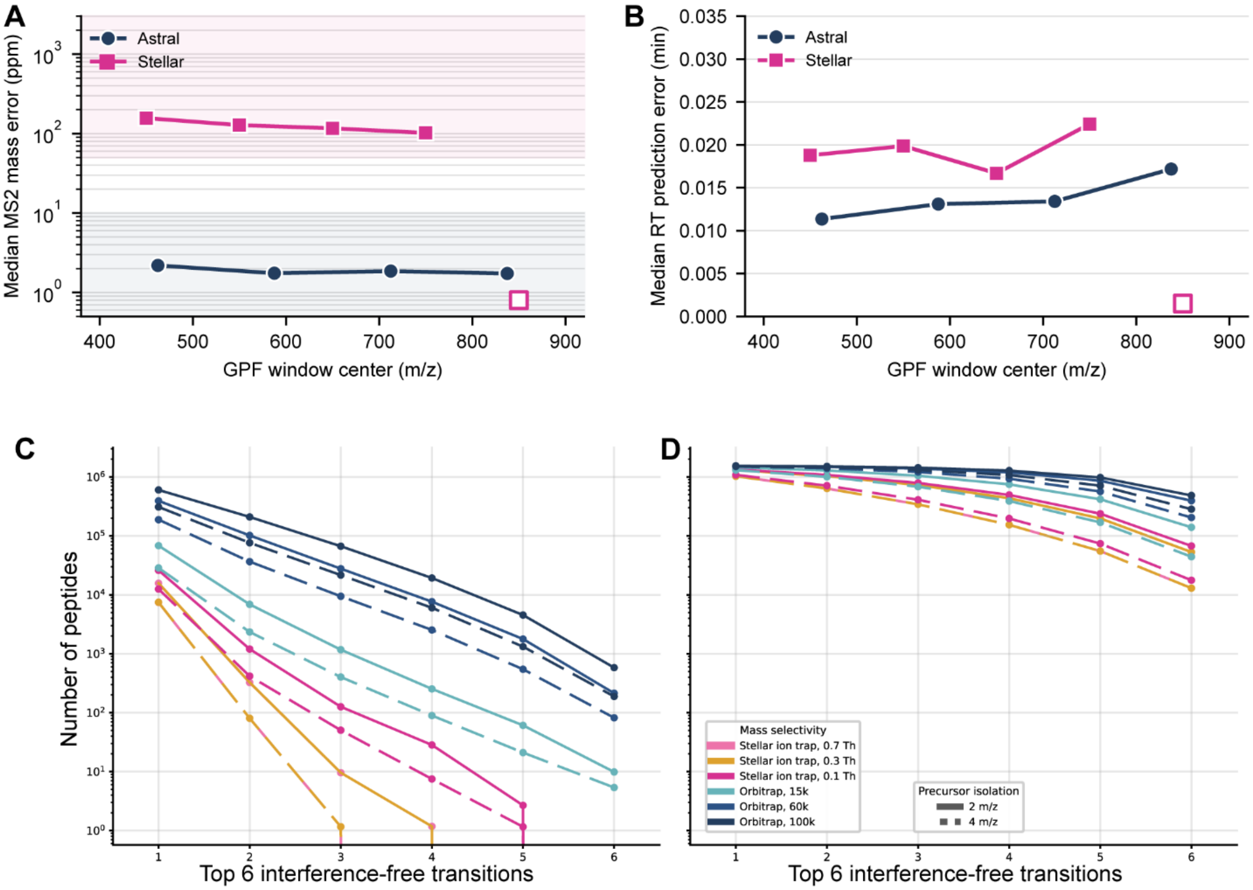


**Fig S5: Mass accuracy and retention time comparison of Orbitrap Astral and Stellar LIT mass spectrometers.** **(A)** Median MS2 mass error (ppm, log y axis) versus GPF window center for Astral (navy circles) and Stellar (magenta squares), with shaded Orbitrap-class (< 10 ppm) and unit-resolution (> 50 ppm) reference bands; the Stellar 800–900 *m/z* window is drawn as a hollow marker. **(B)** Median retention-time prediction error (min, linear y axis) versus GPF window center for Astral (navy circles) and Stellar (magenta squares), the Stellar 800–900 *m/z* window again drawn as a hollow marker. The modelled number of peptides retaining n interference-free transitions **(C)** without retention time filtering and **(D)** with retention time filtering (± 0.2 min).

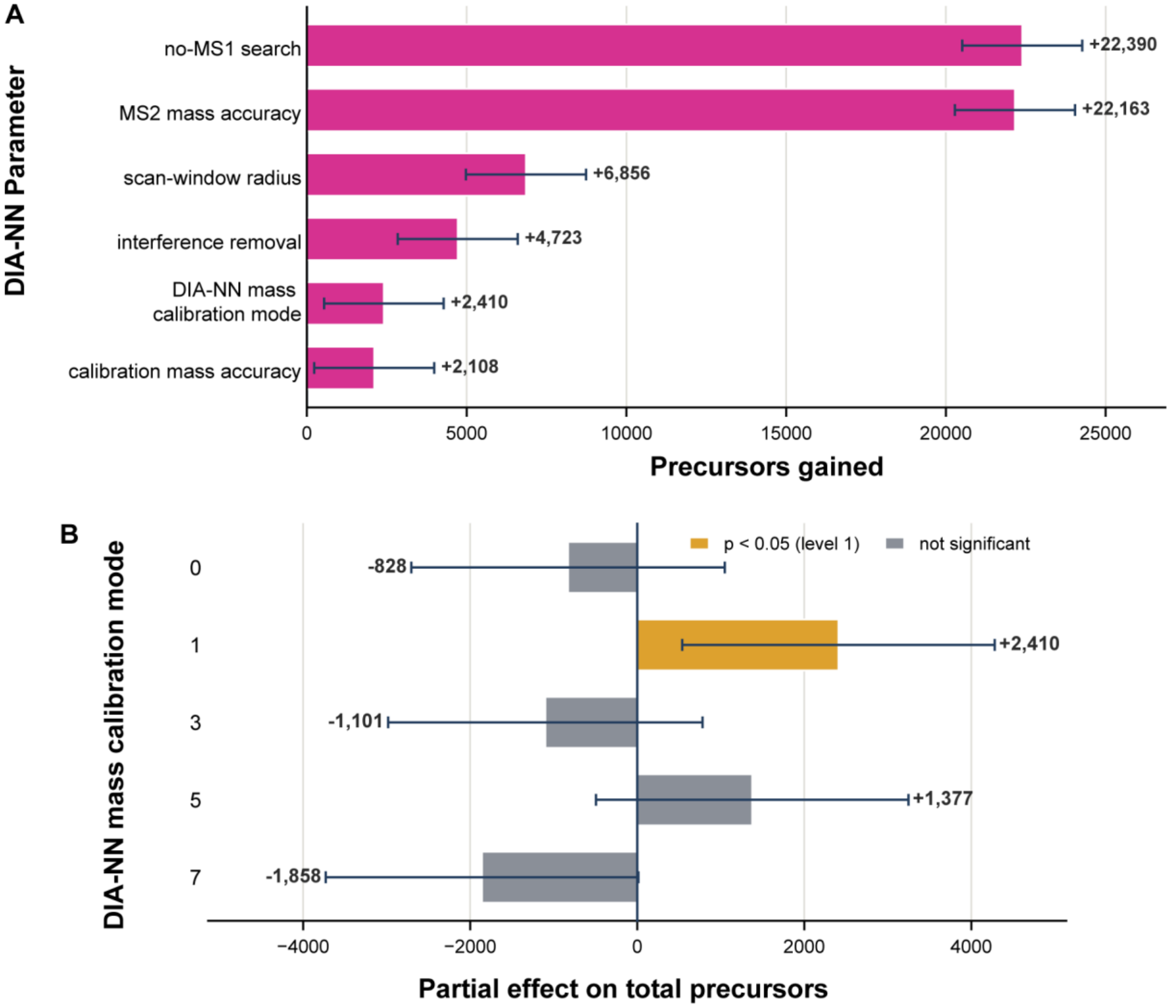


**Fig S6:** DSD effects for DIA-NN optimization. **(A)** Significant parameters for DIA-NN. **(B)** Results from assessment of calibration type for DIA-NN.

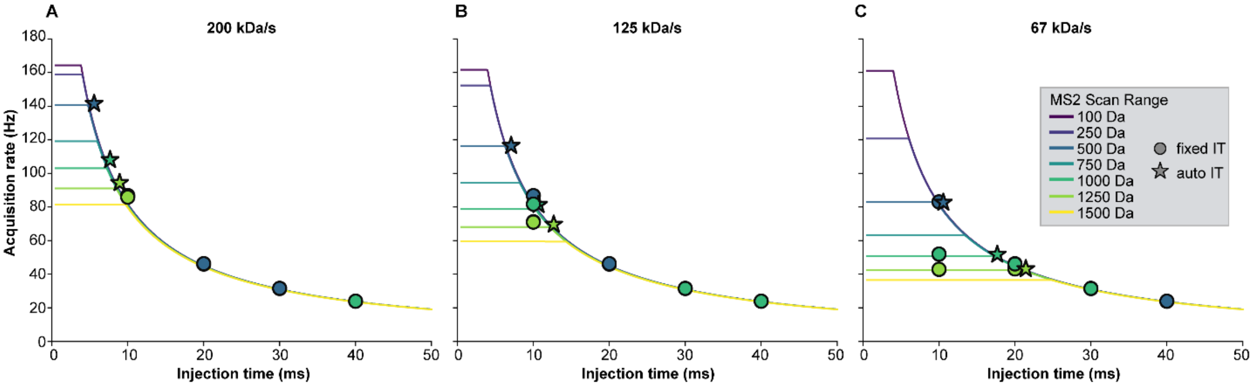


**Figure S7:** Achieved MS2 acquisition rate (Hz) as a function of injection time for each of the three scan-rate settings (A, 200; B, 125; C, 67 kDa/s), with higher-energy collisional dissociation (HCD). Lines are the modelled relationship, one per MS2 scan range, and markers are measured values, circles for fixed maximum injection times and stars for automatic injection time.

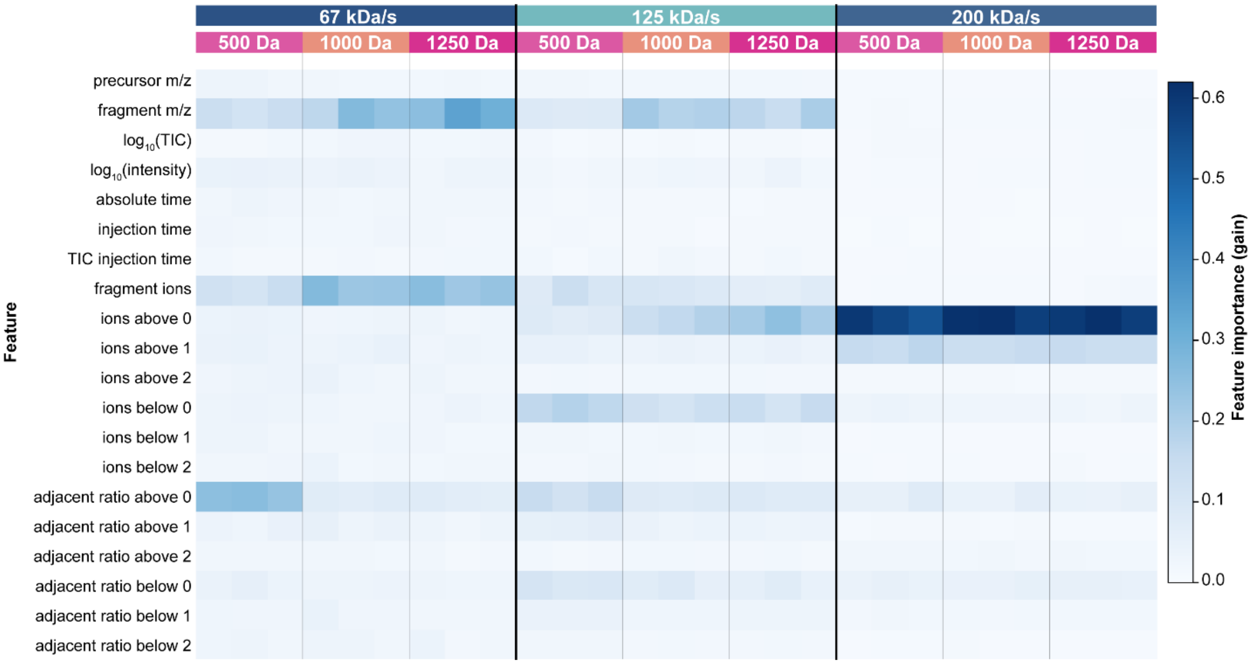



**Figure S8:** XGBoost feature importance for the MARS (mass-accuracy recalibration) model, shown for all 27 calibration runs.

**Table S1.** Data-independent acquisition parameters by experiment. Precursor isolation spanned *m/z* 400–900 in every method. All Stellar methods included an ion-trap MS1 survey (67 kDa/s, *m/z* 400–900, AGC target 52,500, maximum IT 50 ms). Auto-IT validation was conducted at a spray voltage of 0 V.

| Experiment | Mode | Scan rate (kDa/s) | Isolation (Th) | MS2 scan range[‡] | AGC target | Max IT | NCE |
| --- | --- | --- | --- | --- | --- | --- | --- |
| **Baseline** | GPF[†] | 125 | 1 | 1250 | 100% | Auto | 30 |
| **Auto-IT validation** | Wide-window | 67/125/200 | 8/4/2 | 500/1000/1250 | 100% | 10/20/30/40/Auto | 22 |
| **Scan rate x scan range** | Wide-window | 67/125/200 | 8/4/2 | 500/1000/1250 | 100% | Auto | 22 |
| **AGC target** | Wide-window | 200 | 2 | 1000 | 25%-200% | Auto | 22 |
| **CE** | Wide-window | 200 | 2 | 1000 | 50% | Auto | 17-35 |

[†]5- 100 *m/z* windows

[‡]500 Da, 400 *m/z*-900 *m/z*; 1000 Da, 200 *m/z*-1200 *m/z*; 1250 Da, 200 *m/z*-1450 *m/z*

**Table S2:** Features used in MARS XGboost regression model.

| Feature type | Feature | Meaning |
| --- | --- | --- |
| Peak | Precursor *m/z* | Isolation window target *m/z* |
| | Fragment *m/z* | The reference *m/z* |
| | Log intensity | Log10 of peak intensity |
| | Log TIC | Log10 of the spectrum’s summed intensity |
| Charge | Injection time | Ion injection time in seconds |
| | TIC injection time | Summed intensity x injection time |
| | Fragment ions | Peak intensity x injection time; the peak’s ion count |
| Space-charge | Ions above 0 | *m/z* + 0.5 to *m/z* + 1.5 |
| | Ions above 1 | *m/z* + 1.5 to *m/z* + 2.5 |
| | Ions above 2 | *m/z* + 2.5 to *m/z* + 3.5 |
| | Ions below 0 | *m/z* – 1.5 to *m/z* – 0.5 |
| | Ions below 1 | *m/z* – 2.5 to *m/z* – 1.5 |
| | Ions below 2 | *m/z* – 3.5 to *m/z* – 2.5 |
| | Adjacent ratio above 0 | Ions above 0 / fragment ions |
| | Adjacent ratio above 1 | Ions above 1 / fragment ions |
| | Adjacent ratio above 2 | Ions above 2 / fragment ions |
| | Adjacent ratio below 0 | Ions below 0 / fragment ions |
| | Adjacent ratio below 1 | Ions below 1 / fragment ions |
| | Adjacent ratio below 2 | Ions below 2 / fragment ions |
| Other | Absolute time | Seconds since earliest acquisition in cohort |
| | RFA/RFC temp | RF generator temperature |

**Table S3:** Flags used during DIA-NN analysis. *Note, using standard flags alone, zero precursors were identified by DIA-NN. Thus, baseline includes the additional flags.

| **Stage** | **DIA-NN flags** |
| --- | --- |
| Standard flags* | --qvalue 0.01 --matrices --gen-spec-lib --unimod4 --reanalyse --rt-profiling |
| Out-of-box baseline | --qvalue 0.01 --matrices --gen-spec-lib --unimod4 --reanalyse --rt-profiling --mass-acc-cal 900 --individual-mass-acc --individual-windows |
| + MS/MS-only search | --qvalue 0.01 --matrices --gen-spec-lib --unimod4 --reanalyse --rt-profiling --mass-acc-cal 900 --individual-mass-acc --individual-windows --no-ms1 |
